# Genome mining predicts diverse antiphage defense systems and biosynthetic gene clusters in *Streptomyces deccanensis* AA431

**DOI:** 10.64898/2026.12.25.776710

**Authors:** Saumya Kumari, Amit Maurya, Rakesh Sharma

## Abstract

*Streptomyces* species are well-known producers of bioactive secondary metabolites; however, genomic literature on *Streptomyces deccanensis* remains limited, with only a single type-strain genome (KCTC 19241□) previously characterized. Here, genome analysis of *Streptomyces deccanensis* AA431, isolated from soil, comprising 10.19 Mbp across two contigs, is reported. Digital DNA-DNA hybridization (dDDH) and average nucleotide identity (ANI) values against *S. deccanensis* KCTC 19241□ were 85.6% and 97.7%, respectively, confirming species assignment. Annotation predicted 8,879 protein-coding genes; 15.66% were putative transporters, and 353 were carbohydrate-active enzymes (CAZymes). Genome mining identified 33 biosynthetic gene clusters (BGCs), including 14 orphan singletons with no MIBiG 4.0 matches, while others resembled clusters predicted to encode lipopeptide rotihibin A, the lasso peptide citrulassin D, and siderophores (desferrioxamin B and scabichelin). DefenseFinder identified 19 candidate antiphage defense loci (12 complete, 7 partial), including two defense islands, three CBASS, and six abortive-infection loci, alongside partial Type IV candidates (McrBC, Other_Type_IV). However, no CRISPR–Cas or Type I–III restriction–modification systems were found. Five IS200/IS605-associated *tnpB* genes were also found. Comparative genomics with type strain KCTC 19241□ revealed a similar CAZyme repertoire and BGCs for geosmin, hopene, desferrioxamin B, and rotihibin A, but differed in a few BGCs and predicted defense systems; only the type strain carried a Type I-E CRISPR-Cas system.

## Introduction

*Streptomyces* is a genus of filamentous, Gram-positive bacteria widely distributed in soils, characterized by large, linear chromosomes (typically 8–12 Mbp) with a high G+C content (Bentley et al. 2002; Ohnishi et al. 2008). Members of this genus devote a substantial fraction of their coding capacity to secondary metabolism, solute transport, and morphological regulation, enabling the production of diverse bioactive metabolites including antibiotics, antifungals, antiparasitic agents, and herbicides (Bérdy 2005; Hopwood 2007). The genus also includes plant pathogens such as *Streptomyces scabiei*, the causal agent of common scab of potato, demonstrating substantial ecological divergence among closely related lineages (Loria et al. 2006).

Recent advances in high-throughput sequencing and genome-mining frameworks have enabled comprehensive profiling of the metabolic and antiviral repertoires of actinobacteria. A single *Streptomyces* genome typically encodes 20–40 biosynthetic gene clusters (BGCs), many of which remain silent under standard laboratory culture conditions (Navarro-Muñoz et al. 2020). *In silico* genome mining and sequence similarity networking allow the classification of both characterized and orphan clusters (Miethke et al. 2021; Zdouc et al. 2025). Beyond secondary metabolism, bacteria deploy diverse innate antiviral defense systems, including cyclic oligonucleotide-based antiphage signaling systems (CBASS), abortive infection (Abi) modules, and bacteriophage exclusion (BREX) systems, while transposon-associated TnpB nucleases have been identified as evolutionary ancestors of class 2 CRISPR-Cas effectors (Doron et al. 2018; Bernheim and Sorek 2020; Altae-Tran et al. 2021; Karvelis et al. 2021). For taxonomic classification, digital DNA-DNA hybridization (dDDH) and average nucleotide identity (ANI) provide robust genome-based species boundaries (Richter and Rosselló-Móra 2009; Meier-Kolthoff et al. 2013; Chun et al. 2018).

*Streptomyces deccanensis* remains underrepresented in public genome databases. The species was originally described from soil in the Deccan Plateau of India with type strain KCTC 19241□ (Dastager et al. 2008), and only a single reference genome (GCF_022385335.1) had been publicly documented before this study; that genome lacks detailed functional annotation. Although *S. deccanensis* sits within a broader phylogenetic neighborhood that includes scab-causing species such as *Streptomyces scabiei*, *Streptomyces caniscabiei*, and *Streptomyces griseiscabiei*, its phytopathogenic potential remains untested. High-quality genome sequences of isolates within this species are therefore valuable for resolving intra-species genomic diversity and metabolic potential.

In this study, we report the hybrid genome assembly (Oxford Nanopore and Illumina) of *Streptomyces deccanensis* strain AA431, isolated from the soil. We characterized its taxonomic placement, functional and domain annotations, biosynthetic gene clusters, carbohydrate-active enzymes (CAZymes), predicted antiviral defense systems, and *tnpB* loci, along with a comparative analysis against the type strain KCTC 19241□. This work establishes an annotated genomic baseline for *S. deccanensis* AA431 to guide future experimental investigations of its secondary metabolism and environmental interactions.

## Materials and Methods

### Sample Collection and Isolation

Soil was sampled at 5-10 cm depth at the CSIR-Institute of Genomics and Integrative Biology (IGIB) campus in New Delhi, India (28.5548°N, 77.2737°E). Samples were serially diluted in sterile phosphate-buffered saline (PBS) in 50 mL Falcon tubes and plated onto Actinomycete Isolation Agar (AIA). Plates were incubated at 30 °C for 4 days, and morphologically distinct colonies were repeatedly subcultured onto fresh AIA plates to verify culture purity. Purified isolates were preserved as 20% (v/v) glycerol stocks at −80 °C and sent to MTCC (Microbial Type Culture Collection and Gene Bank) at CSIR-IMTECH, Chandigarh.

### Genome Sequencing, Assembly and Polishing

A single purified colony was inoculated into 5.0 mL Luria-Bertani (LB) broth and incubated at 30 °C with shaking for 4 days to obtain mycelial biomass. Total genomic DNA was extracted using the DNeasy PowerLyzer (Qiagen), and DNA integrity and concentration were verified *via* 0.8% (w/v) agarose gel electrophoresis and a Qubit fluorometer (Invitrogen), respectively. Short-read libraries were prepared using the Twist EF 2.0 kit and sequenced on Illumina NextSeq 2000 platforms (paired-end, 2 × 301 bp, 600 cycles). Long-read libraries were prepared using the Oxford Nanopore Technologies (ONT) SQK-NBD114.96 kit and sequenced on P2 Solo instrument using R10.4.1 flow cells.

Raw ONT POD5 files were basecalled using Dorado (v0.7.2; https://github.com/nanoporetech/dorado) with the high-accuracy model (dna_r10.4.1_e8.2_400bps_hac@v4.3.0), and read quality metrics were evaluated using NanoPlot (v1.47.1; De Coster and Rademakers 2023). Illumina paired-end reads were assessed with FastQC (v0.12.1; https://www.bioinformatics.babraham.ac.uk/projects/fastqc/) before and after adapter trimming and quality filtering with Trimmomatic (v0.39; Bolger et al. 2014) (using the parameters ILLUMINACLIP:TruSeq3-PE.fa:2:30:10 LEADING:30 TRAILING:30 SLIDINGWINDOW:4:15 MINLEN:35). Long reads were assembled de novo using Flye (v2.9.6; Kolmogorov et al. 2019) with an estimated genome size of 8 Mb (--genome-size 8m), a target assembly coverage of 100× (--asm-coverage 100), and three internal polishing iterations (--iterations 3). Illumina paired-end reads were aligned against the corresponding Flye assemblies using BWA-MEM (v0.7.19; Li 2013), and the resulting alignments were sorted and indexed using SAMtools (Danecek et al., 2021). The hybrid genome assemblies were polished using Pilon (v1.24; Walker et al. 2014). A single round of Pilon polishing was performed using the mapped reads to correct small-scale assembly errors, including single-nucleotide variants and insertions/deletions. Assembly completeness and contamination of the polished genome were assessed using CheckM2 (v1.1.0; Chklovski et al. 2023).

### Phylogenomic and Taxonomic Classification

Taxonomic classification was performed on the Type (Strain) Genome Server (TYGS) using Genome BLAST Distance Phylogeny (GBDP) under the distance formula d4 to compute digital DNA-DNA hybridization (dDDH) values against closely related type strains using the 70% species demarcation threshold (Meier-Kolthoff et al. 2013; Meier-Kolthoff and Göker 2019). A balanced minimum-evolution phylogenomic tree was inferred in TYGS using FastME (v2.1.6.1; Lefort et al. 2015) with 100 pseudo-bootstrap replicates and visualized using the Interactive Tree of Life (iTOL) (Letunic and Bork 2024). Pairwise average nucleotide identity (BLAST-based average nucleotide identity (ANIb) values were calculated *via* JSpeciesWS (Richter et al. 2016).

### Genome Annotation and Functional Analysis

Structural annotation of protein-coding sequences (CDS), tRNAs, rRNAs, and non-coding RNAs was performed using Bakta (v1.12.0; Schwengers et al. 2021), and functional subsystem categories were supplemented using Rapid Annotation using Subsystem Technology (RAST) (Aziz et al. 2008). Gene Ontology (GO) terms, Clusters of Orthologous Groups (COG), and Kyoto Encyclopedia of Genes and Genomes (KEGG) pathways were assigned using eggNOG-mapper (v2.1.14) against the eggNOG v5.0 (Huerta-Cepas et al. 2019) database using DIAMOND (Buchfink et al. 2021) in sensitive mode with default cut-offs (minimum hit E-value ≤ 0.001, minimum score ≥ 60, percentage identity ≥ 40%, query/subject coverage ≥ 20%, and the --go_evidence non-electronic filter was applied, retaining only curated/non-electronic GO annotations) (Cantalapiedra et al. 2021); GO category percentages reported were calculated relative to the annotated subset. Protein domains were annotated with InterProScan (v5.65-97.0) against the Pfam database (Jones et al. 2014; Mistry et al. 2021; Paysan-Lafosse et al. 2023), and membrane transporters were classified against the Transporter Classification Database (TCDB) using an E-value threshold of ≤ 1 × 10, sequence identity ≥ 30%, and query coverage ≥ 50% (Saier et al. 2021). Biosynthetic gene clusters (BGCs) were predicted using antiSMASH (v8.0.4) with relaxed (default) detection strictness and all optional detection modules enabled and cross-referenced against MIBiG v4.0 *via* KnownClusterBlast (Blin et al. 2025; Zdouc et al. 2025). BGC sequence similarity networks were constructed using BiG-SCAPE (v2.0.3; Navarro-Muñoz et al. 2020; Draisma et al. 2026), run mode (--mode glocal), inclusion of the --mibig flag (against MIBiG 4.0), and handling of hybrid BGCs alongside the 0.30 distance cutoff and visualized in Cytoscape (v3.10; Shannon et al. 2003); clusters lacking links to MIBiG reference nodes (distance > 0.30) were classified as orphan singletons. NRPS adenylation (A) domain substrate specificities were predicted using the integrated antiSMASH NRPS/PKS substrate predictor based on the 10-residue Stachelhaus code (Stachelhaus et al. 1999). Carbohydrate-active enzymes (CAZymes) and putative substrates were annotated using dbCAN3 (dbCAN3 HMMs, DIAMOND against CAZy, and HMMER against dbCAN3-sub), retaining hits supported by at least two tools under default thresholds (Zheng et al. 2023).

### Antimicrobial Resistance, Prophage, Insertion Sequences and Defense

Antimicrobial resistance (AMR) determinants were screened using ABRicate (v1.0.1; Seemann 2020) against the NCBI AMRFinderPlus database with minimum identity (--minid) and minimum coverage (--mincov) thresholds of 80% and 80%, respectively. Insertion sequences (IS) were identified using ISEScan (v1.7.3; Xie and Tang 2017). Putative prophage regions were predicted using VirSorter2 (v2.2.4; Guo et al. 2021) and VIBRANT (v1.2.1; Kieft et al. 2020) under default parameters. Prokaryotic antiviral defense systems were identified using DefenseFinder (v2.0.0) against the DefenseFinder models database (v2.0.2; Tesson et al. 2022), reporting both complete systems (system wholeness = 1.00) and partial/candidate loci. For comparative visualization, subtypes belonging to the same defense system family (e.g., CBASS, Avs, and 6A_MBL variants) were consolidated into single families, while all remaining systems were counted individually.

### Transposon Associated TnpB (OMEGA) System Characterization

Transposon-associated *tnpB* endonuclease loci were identified from ISEScan (Xie and Tang 2017) and Bakta annotation outputs, and flanking genomic neighborhoods were inspected for transposase genes (*tnpA*), tRNA integration sites, and adjacent defense genes. Conserved protein domains in full-length and truncated *TnpB* sequences were mapped using InterProScan against Pfam, NCBIfam, and TIGRFAM (Haft et al. 2013). Multiple sequence alignment of the five *S. deccanensis* AA431 *TnpB* paralogues (ALDNJC_05024, ALDNJC_06444, ALDNJC_05102, ALDNJC_07845, and ALDNJC_05240) was performed using MAFFT (v7.511; Katoh and Standley 2013). Pairwise amino acid sequence identities (Fig. S3B) and conservation of the RuvC-I, RuvC-II, and RuvC-III catalytic-triad motifs (Fig. S3D) were subsequently determined from the resulting alignment. Secondary structure prediction and minimum free energy (MFE, ΔG) calculation for the candidate ωRNA region downstream of *tnpB* were performed using RNAfold (v2.6.4) from the ViennaRNA package under default parameters (37 °C) (Lorenz et al. 2011).

### Comparative Genome Retrieval and Re-Annotation

The complete genome of *Streptomyces deccanensis* type strain KCTC 19241□ (NCBI RefSeq assembly GCF_022385335.1; chromosome accession NZ_CP092431.1) was retrieved from NCBI RefSeq, which was, as of 15 July 2026, the only publicly available genome for this species. To ensure uniform comparative baselines, KCTC 19241□ was re-annotated in parallel with AA431 using identical software versions and parameters: Bakta (v1.12.0), antiSMASH (v8.0.4), BiG-SCAPE (v2.0.3) against MIBiG v4.0, dbCAN3 (≥2-tool consensus), and DefenseFinder (v2.0.0; models v2.0.2).

## Results

### Genome Assembly

Hybrid assembly of *S. deccanensis* AA431 using 158,495 ONT long reads (mean read length 11,823 bp; ∼184× coverage) followed by short-read polishing with Illumina paired-end sequencing data, 4,859,842 raw reads (mean length ∼301 bp) were filtered with Trimmomatic, yielding 4,634,820 quality-filtered reads (95.37% survival; 225,022 reads removed) yielded a near-complete genome of 10,187,481 bp (10.19 Mbp) assembled into two contigs (Table S1). Contig 1 spans 9,861,038 bp and contig 2 spans 326,443 bp, giving an assembly N50 of 9,861,038 bp (L50 = 1) and a G+C content of 71.03%. CheckM2 estimated 100% genome completeness with 0.06% contamination.

### Taxonomy

Phylogenomic reconstruction on the TYGS platform placed AA431 in a monophyletic clade with *S. deccanensis* type strain KCTC 19241□ with 100% pseudo-bootstrap support (Fig. 1A).

**Fig. 1:**
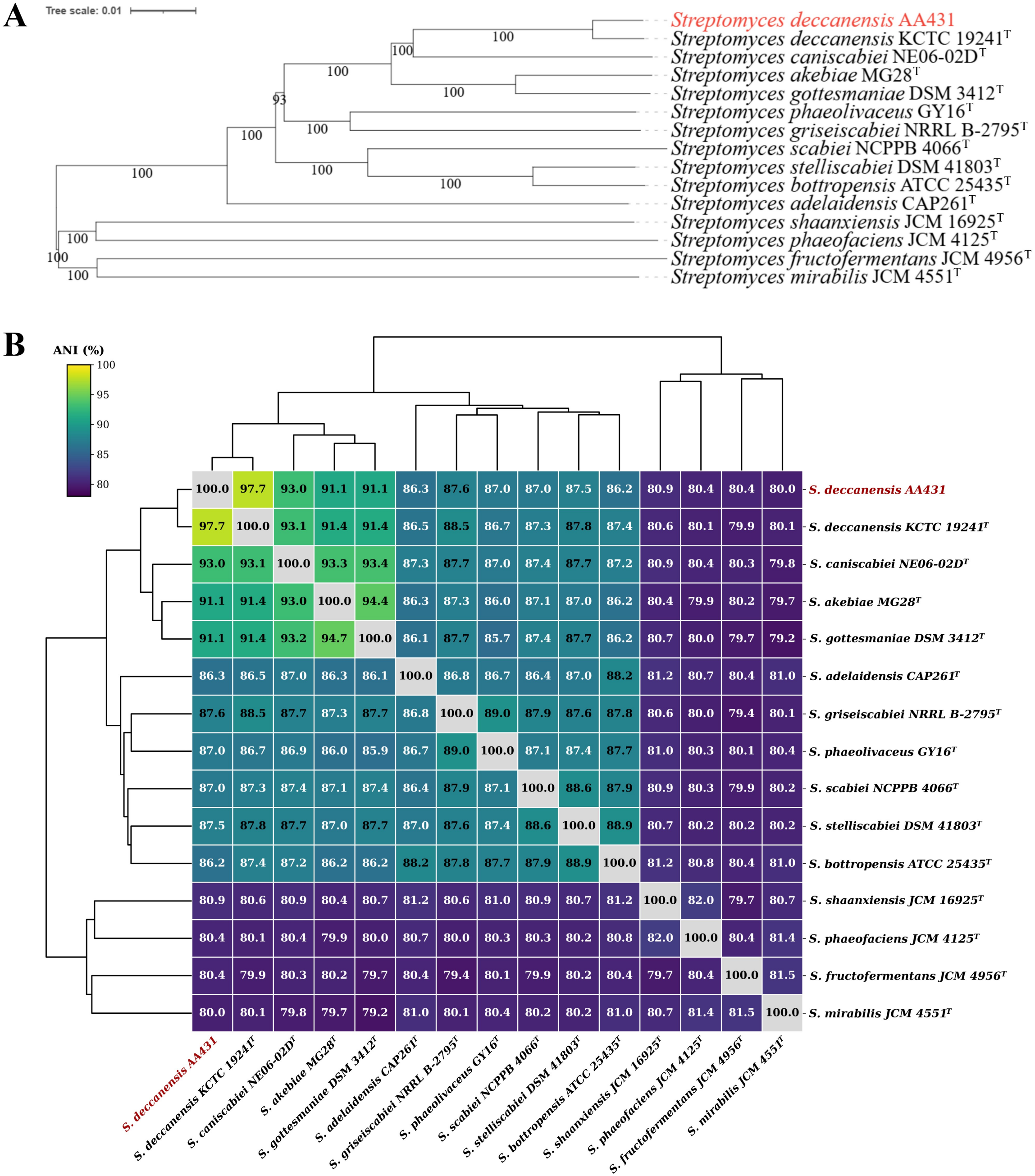
Phylogenomic analysis and Average Nucleotide Identity (ANIb) *of Streptomyces deccanensis* AA431. **(A)** Whole-genome sequence-based phylogenomic tree inferred on the Type (Strain) Genome Server (TYGS) via Genome BLAST Distance Phylogeny (GBDP) under distance formula d4 and balanced FastME (v2.1.6.1) tree estimation. The tree is midpoint-rooted (TYGS default); no outgroup was specified. Branch labels indicate pseudo-bootstrap support values from 100 replicates. **(B)** Heat map of pairwise BLAST+-based average nucleotide identity (ANIb) values calculated in JSpeciesWS between *Streptomyces deccanensis* AA431 and closely related *Streptomyces* type strains.

Pairwise comparison between AA431 and KCTC 19241□ yielded a dDDH (d4) value of 85.6% (95% confidence interval: 82.9–87.9%), an ANIb value of 97.7%, and a G+C content difference of 0.1% (Fig. 1B; Table S4), exceeding the accepted prokaryotic species demarcation thresholds of 70% dDDH and 95–96% ANI (Chun et al. 2018). All other closely related type strains fell well below species-level thresholds, including *S. caniscabiei* NE06-02D (dDDH 49.4%, ANIb 93.0%), *S. gottesmaniae* DSM 3412 (dDDH 46.8%, ANIb 91.1%), *S. akebiae* MG28 (dDDH 46.7%, ANIb 91.1%), *S. griseiscabiei* NRRL B-2795 (dDDH 37.6%, ANIb 87.6%), and *S. scabiei* NCPPB 4066 (dDDH 35.2%, ANIb 87.0%) (Fig. 1; Table S4). These values confirm the assignment of strain AA431 to *S. deccanensis*.

### Structural Annotation

Bakta predicted 8,879 protein-coding sequences (CDS) across the 10.19 Mbp assembly (2 contigs combined), yielding an overall coding density of 87.8% (Table S2). The non-coding RNA repertoire comprised 73 tRNAs, 18 rRNAs organized into six complete rrn operons (each containing 16S, 23S, and 5S rRNA genes), one tmRNA, and 18 miscellaneous non-coding RNAs. Additionally, the genome contained a single origin of replication (oriC) and 186 pseudogenes. A total of 1,439 CDS (16.21%) were annotated as hypothetical proteins of unknown function.

### Functional Annotation

Using eggNOG-mapper, 8,209 of the 8,879 CDS (92.45%) were assigned to known orthologous groups, leaving 670 unassigned CDS (7.55%; Table S3). Among the 728 CDS assigned multi-label Gene Ontology (GO) terms (Fig. S1A), biological process annotations were dominated by cellular processes (55.6%) and metabolic processes (55.2%); molecular functions were enriched in catalytic activity (48.4%), binding (26.0%), and transferase activity (16.6%); and cellular components were primarily associated with the cell periphery (54.8%) and plasma membrane (48.8%). In the COG classification (Fig. S1B), excluding category S (function unknown; 1,351 CDS), the most abundant functional categories were transcription (K; 1,043 CDS), carbohydrate transport and metabolism (G; 751 CDS), and amino acid transport and metabolism (E; 724 CDS). KEGG pathway mapping (Fig. S1C) assigned 1,059 CDS to general metabolic pathways, 439 to secondary metabolite biosynthesis, and 224 to ABC transporters, as well as 87 to two-component signal transduction and 111 to quorum-sensing modules. RAST subsystem annotation (Fig. S1D) assigned a subset of the proteome to functional subsystems, led by amino acids and derivatives (473 CDS), carbohydrates (462 CDS), protein metabolism (229 CDS), fatty acids, lipids, and isoprenoids (216 CDS), cofactors, vitamins, and pigments (215 CDS), respiration (132 CDS), metabolism of aromatic compounds (124 CDS), and nucleosides and nucleotides (118 CDS).

Additional RAST subsystems encompassed stress response (62 CDS), virulence, disease, and defense (57 CDS), iron acquisition and metabolism (47 CDS), cell wall and capsule synthesis (35 CDS), regulation and cell signaling (29 CDS), phosphorus, sulfur, nitrogen, and potassium metabolism (10–26 CDS each), mobile genetic element–associated functions classified under the phages, prophages, and plasmids subsystems (10 CDS), and dormancy and sporulation (8 CDS).

### Domain Annotation

InterProScan/Pfam profiling revealed a high abundance of membrane transport, transcriptional regulation, and signal transduction domains (Fig. S1E). Prominent transporter families included ABC transporter ATP-binding domains (171 proteins), binding-protein-dependent transport system inner membrane components (124), and major facilitator superfamily (MFS) transporters (116). Among transcriptional regulators, TetR-family regulators (141 proteins) were the most abundant, followed by GerE, GntR, and sigma-70 region 2 factors. Other abundant signaling and enzymatic domains included two-component response regulators, histidine kinases, serine/threonine protein kinases, alpha/beta hydrolases, GNAT acetyltransferases, and alcohol dehydrogenases.

Classification against TCDB assigned 1,391 CDS (15.66% of the 8,879 CDS) to putative transmembrane transport systems across seven TCDB classes and one unclassified group (Fig. S1F). Primary active transporters (Class 3) formed the largest group (605 CDS; 43.5%), dominated by ABC transporters involved in nutrient uptake, osmoprotection, and efflux of secondary metabolites or xenobiotics. Electrochemical potential-driven transporters (Class 2) accounted for 294 CDS (21.1%), followed by incompletely characterized transport systems (Class 9; 179 CDS; 12.9%), channels and pores (Class 1; 139 CDS; 10.0%), and accessory transport factors (Class 8; 101 CDS; 7.3%). Minor classes comprised group translocators (Class 4; 60 CDS; 4.3%), transmembrane electron carriers (Class 5; 11 CDS; 0.8%), and unclassified transporters (2 CDS; 0.1%).

### Biosynthetic Cluster Prediction

Genome mining with antiSMASH (v8.0.4) predicted 33 BGCs in AA431, comprising 7 terpenes, 7 non-ribosomal peptide synthetase (NRPS)/NRPS-like clusters, 6 ribosomally synthesized and post-translationally modified peptide (RiPP) clusters, 5 siderophore/metallophore clusters, 3 polyketide synthase (PKS) clusters, and 5 other specialized metabolite clusters (Fig. 2A; Table S5). The 33 regions were partitioned into four mutually exclusive KnownClusterBlast similarity tiers against characterized actinobacterial pathways in MIBiG 4.0: high (≥0.75; *n* = 12), moderate (0.50–0.74; *n* = 4), low (<0.50; *n* = 3), and uncharacterized orphans with no significant match (*n* = 14).

**Fig. 2:**
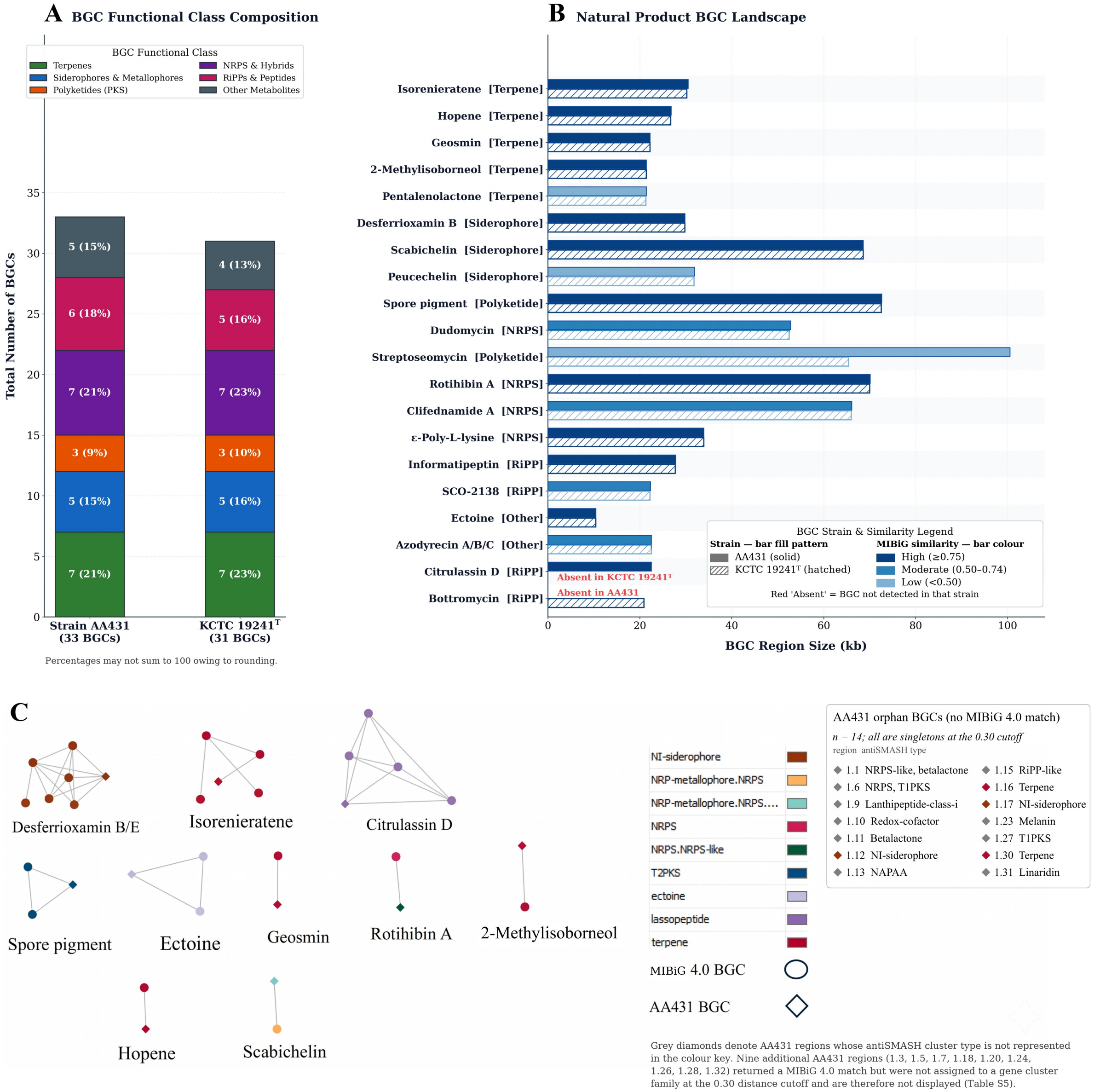
Biosynthetic Gene Cluster (BGC) Landscape. **(A)** Class-level composition of antiSMASH-predicted BGCs in strain AA431 (n = 33) and type strain KCTC 19241□ (n = 31). Categories include terpenes, siderophores, polyketides (PKS), non-ribosomal peptide synthetases (NRPS), ribosomally synthesized and post-translationally modified peptides (RiPPs), and other pathways. Hybrid BGCs are assigned to a single primary class based on their core biosynthetic machinery, and NAPAA loci (Regions 1.13 and 1.26) are grouped under NRPS & Hybrids. Percentages may not sum to 100 owing to rounding. **(B)** Cluster span (kb) and KnownClusterBlast similarity tiers against MIBiG 4.0 for predicted BGCs in strain AA431 (solid bars) and type strain KCTC 19241□ (hatched bars). Color shades denote MIBiG similarity tiers (dark blue: high, ≥ 0.75; medium blue: moderate, 0.50–0.74; light blue: low, < 0.50). “Absent” marks the strain lacking the cluster: citrulassin D in KCTC 19241□ and bottromycin in AA431. **(C)** BiG-SCAPE sequence similarity network mapping annotated AA431 BGCs to reference pathways in MIBiG 4.0. Nodes represent individual clusters (circles: MIBiG; diamonds: AA431), colored by class.

Twelve clusters exhibited high KnownClusterBlast similarity (≥0.75), comprising scabichelin (Region 1.33; 1.25), rotihibin A (Region 1.29; 0.92), citrulassin D (Region 1.21; 0.86), geosmin (Region 1.14; 0.85), 2-methylisoborneol (Region 1.4; 0.85), isorenieratene (Region 1.2; 0.85), ectoine (Region 1.25; 0.85), desferrioxamin B (Region 1.22; 0.85), hopene (Region 1.8; 0.81), spore pigment (Region 1.19; 0.79), informatipeptin (Region 1.3; 0.77), and ε-poly-L-lysine (Region 1.26; 0.77). Four clusters fell within the moderate-similarity tier (0.50–0.74): clifednamide A (Region 1.7; 0.73), dudomycin A (Region 1.20; 0.65), azodyrecin A/B/C (Region 1.28; 0.50), and SCO-2138 (Region 1.24; 0.50). Three clusters showed low similarity (<0.50) to reference pathways: streptoseomycin (Region 1.5; 0.45), pentalenolactone (Region 1.18; 0.43), and peucechelin (Region 1.32; 0.41). The remaining 14 clusters were orphans with no significant MIBiG 4.0 match (Table S5).

A complete NRPS/NRPS-like hybrid BGC (Region 1.29) was identified on contig 1 spanning 69,985 bp (coordinates 9,099,833–9,169,817 bp), showing high sequence conservation with the characterized rotihibin A (*rth*) cluster (Table S5). The core biosynthetic assembly line comprises a central NRPS megasynthase (∼17 kb; coordinates ∼9,133,000–9,150,000 bp) with an auxiliary NRPS-like module (∼9,119,000–9,121,000 bp) and is flanked by tailoring cassettes predicted to mediate fatty-acyl activation, amino acid modification, and lipopeptide cyclization (Fig. S2). A putative LuxR-family transcriptional regulator (ctg1_7930; 9,117,107–9,119,803 bp) and a two-gene ABC transporter locus encoding an ABC-2 type permease (ctg1_7935; 9,125,484–9,126,482 bp) and an ATP-binding protein (ctg1_7936; 9,126,479–9,127,441 bp) were located within Region 1.29, along with a downstream major facilitator superfamily (MFS) transporter (ctg1_7950; 9,155,523–9,156,800 bp). Two TTA leucine codons were also detected, located within an uncharacterized gene (ctg1_7925; 9,109,075–9,109,077 bp) and the ABC transporter ATP-binding gene (ctg1_7936; 9,127,370–9,127,372 bp).

Sequence similarity networking with BiG-SCAPE against MIBiG 4.0 grouped conserved clusters such as desferrioxamin B (Region 1.22), citrulassin D (Region 1.21), ectoine (Region 1.25), and spore pigment (Region 1.19) into established gene cluster families (GCF) at the 0.30 distance cutoff, whereas 23 clusters remained unlinked singletons (distance greater than 0.30; Fig. 2C). These 23 singletons comprised 14 orphan BGCs lacking any KnownClusterBlast match to MIBiG 4.0 (Table S5) and 9 additional clusters (Regions 1.3, 1.5, 1.7, 1.18, 1.20, 1.24, 1.26, 1.28, and 1.32) that returned a MIBiG 4.0 match but remained unlinked at the 0.30 threshold.

Substrate specificity prediction of NRPS adenylation (A) domains using the 10-residue Stachelhaus code (Stachelhaus et al. 1999) identified both close database matches and low-identity or gapped motifs (Table S6). Within Region 1.29 (rotihibin A locus; Fig. S2C), all four modules of the core NRPS megasynthase (ctg1_7941 / ALDNJC_08062) returned 100% 10-AA Stachelhaus identity (97–100% 8 Å active-site match), predicting the linear tetrapeptide sequence Cit–Dab–OH-Asn–Asn (M1: DVWHSGSVTK, L-citrulline; M2: DVWHVGAVDK, 2,4-diaminobutyric acid; M3: DLTKVGEVGK, hydroxy-Asn; M4: DMTKVGEVGK, L-asparagine). The upstream standalone A–PCP module (ctg1_7931 / ALDNJC_08052) strongly predicted L-threonine (DFWSVGMVHK; 100% 10-AA identity, 97% 8 Å match), whereas the downstream standalone A–PCP (ctg1_7960 / ALDNJC_08081) carried a divergent motif (AYYTSAHMLK; 0% identity) with no reliable substrate assignment. Across the remaining NRPS-containing clusters, Region 1.33 carried DVWILGATNK, matching *N*δ-formyl-*N*δ-hydroxy-L-ornithine at 100% similarity within a characterized pathway; and Region 1.6 carried DFWNVGMVHK, matching threonine at 100% similarity within an otherwise orphan cluster.

By contrast, several A domains in intermediate and orphan clusters displayed low reference identity or gapped Stachelhaus motifs, including Region 1.20, which carried DARSHGLINK, showing 53% similarity to glutamine (reference code DACSTGVINK); Region 1.1 carried the gapped motif GL-ATAMARK (0% reference identity); and Region 1.7 carried the gapped motif WMNGGT-LAK (0% reference identity), suggesting distinct substrate-binding pockets that need to be biochemically characterized to identify the corresponding amino acid substrates.

### Carbohydrate Active Enzymes

Annotation against the CAZy database identified 353 CAZyme-encoding genes, comprising 193 glycoside hydrolases (GH; 54.7%), 74 glycosyltransferases (GT; 21.0%), 29 carbohydrate esterases (CE; 8.2%), 21 auxiliary activities (AA; 5.9%), 20 polysaccharide lyases (PL; 5.7%), and 16 non-catalytic carbohydrate-binding modules (CBM; 4.5%) (Fig. 3A).

**Fig. 3:**
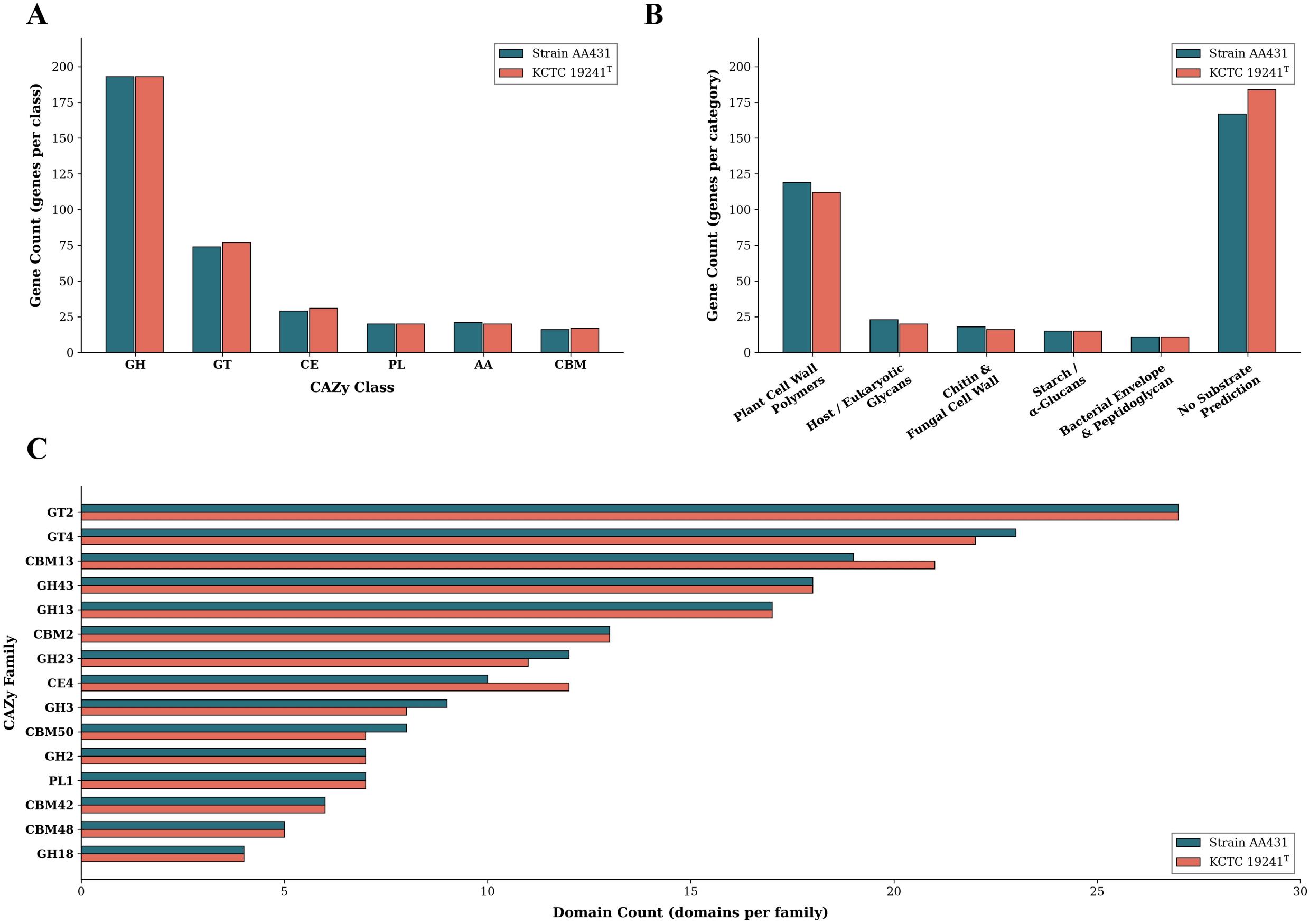
Comparative Carbohydrate-active enzyme (CAZyme) repertoires of *S. deccanensis* AA431 and the type strain KCTC 19241□. **(A)** Class distribution of high-confidence CAZyme genes (≥2-tool consensus in dbCAN3): Glycoside Hydrolases (GH), Glycosyltransferases (GT), Carbohydrate Esterases (CE), Polysaccharide Lyases (PL), Auxiliary Activities (AA), and Carbohydrate-Binding Modules (CBM). **(B)** Inferred dbCAN3-sub substrate categories: plant cell wall polymers, host/eukaryotic glycans, chitin and fungal cell wall, starch and α-glucans, bacterial envelope and peptidoglycan, and CAZymes returning no substrate prediction. **(C)** Frequencies of major CAZy families in strain AA431 and type strain KCTC 19241□.

Based on dbCAN3-sub substrate predictions (Fig. 3B), 186 of the 353 CAZymes (52.7%) were assigned to specific carbohydrate substrates, while 167 loci (47.3%, primarily GTs and uncharacterized families) lacked a substrate prediction. These 186 loci yielded 187 substrate-category assignments (one multi-domain locus carried dual predictions). Plant cell wall polymers constituted the largest functional group with 120 loci (34.0% of all CAZymes; 64.2% of substrate-assigned enzymes): xylan (41 loci), cellulose (18), pectin (16), arabinan (10), β-glucan (9), lignin (8), arabinogalactan (7), xyloglucan (5), β-mannan (4), and rhamnose (2). The remaining substrate-assigned enzymes targeted host/eukaryotic glycans (23 loci; 6.5%), chitin and fungal cell wall polymers (18 loci; 5.1%), α-glucans/starch (15 loci; 4.2%), and bacterial peptidoglycan/envelope polysaccharides (11 loci; 3.1%).

At the family level (Fig. 3C), the most abundant domains were GT2 (27 domains) and GT4 (23 domains), followed by CBM13 (19 domains), GH43 (18 domains across 16 genes), and GH13 (17 domains). Other prominent families included CBM2 (13 domains), GH23 (12 domains), CE4 (10 domains), GH3 (9 domains), CBM50 (8 domains), GH2 (7 domains), PL1 (7 domains), CBM42 (6 domains), CBM48 (5 domains), and GH18 (4 domains). Across modular architectures, 75 CBM domains were identified in total: 59 occurred as accessory modules appended to catalytic CAZyme domains (GH, CE, PL, or AA), whereas 16 were present in proteins lacking an associated catalytic CAZyme domain (classified under the CBM category in Fig. 3A).

### Antimicrobial Resistance, Host Defense and Mobilome

Screening the AA431 assembly with ABRicate against the NCBI AMRFinderPlus (Feldgarden et al. 2021) and CARD databases (Alcock et al. 2023) detected a single putative determinant, the macrolide glycosyltransferase gene *mgt* (GenBank NG_047983.1; 96.73% query coverage, 82.64% nucleotide identity across the BLAST hit span of 2,419,943–2,421,156 bp; Table S7), corresponding to the 1,191 bp coding sequence ALDNJC_02085 on contig 1 (2,419,930– 2,421,120 bp, reverse strand), which encodes a glycosyltransferase homologue associated with macrolide inactivation. At the translated protein level, this 396-amino-acid sequence shares 92.93% identity with a macrolide-inactivating glycosyltransferase from *Streptomyces caniscabiei* (GenBank MDX3731166.1), consistent with an intrinsic glycosyltransferase homologue.

DefenseFinder profiling indicated that *S. deccanensis* AA431 lacks canonical CRISPR-Cas adaptive immunity and classical Type I–III restriction-modification (R-M) systems, and instead identified 19 candidate antiviral defense loci across 14 consolidated defense system families (Table S8). Of these, 12 met the full system-completeness threshold (wholeness = 1.00), and 7 were partial candidates. Fourteen loci were located on contig 1 and five on contig 2 (Table S8). By predicted mechanism, the 19 loci comprised seven nucleic-acid cleavage/degradation systems (Wadjet_II, Gabija, McrBC, Other_Type_IV, Prometheus and two 6A_MBL loci), six abortive-infection/cell-arrest systems (Avs2, Avs3, Avs19, Lamassu_Mrr, DRT-like UG23_NUDIX and RosmerTA), three cyclic-nucleotide signaling loci (CBASS_I_TM, CBASS_II_TM and CBASS_II_HNH), one epigenetic-exclusion system (BREX_II), one predicted chemical-defense locus (Lanthiphage) and one single-gene system of uncharacterized mechanism (DS-11, a CBS-domain protein) (Fig. 4 and 5; Table S8).

**Fig. 4:**
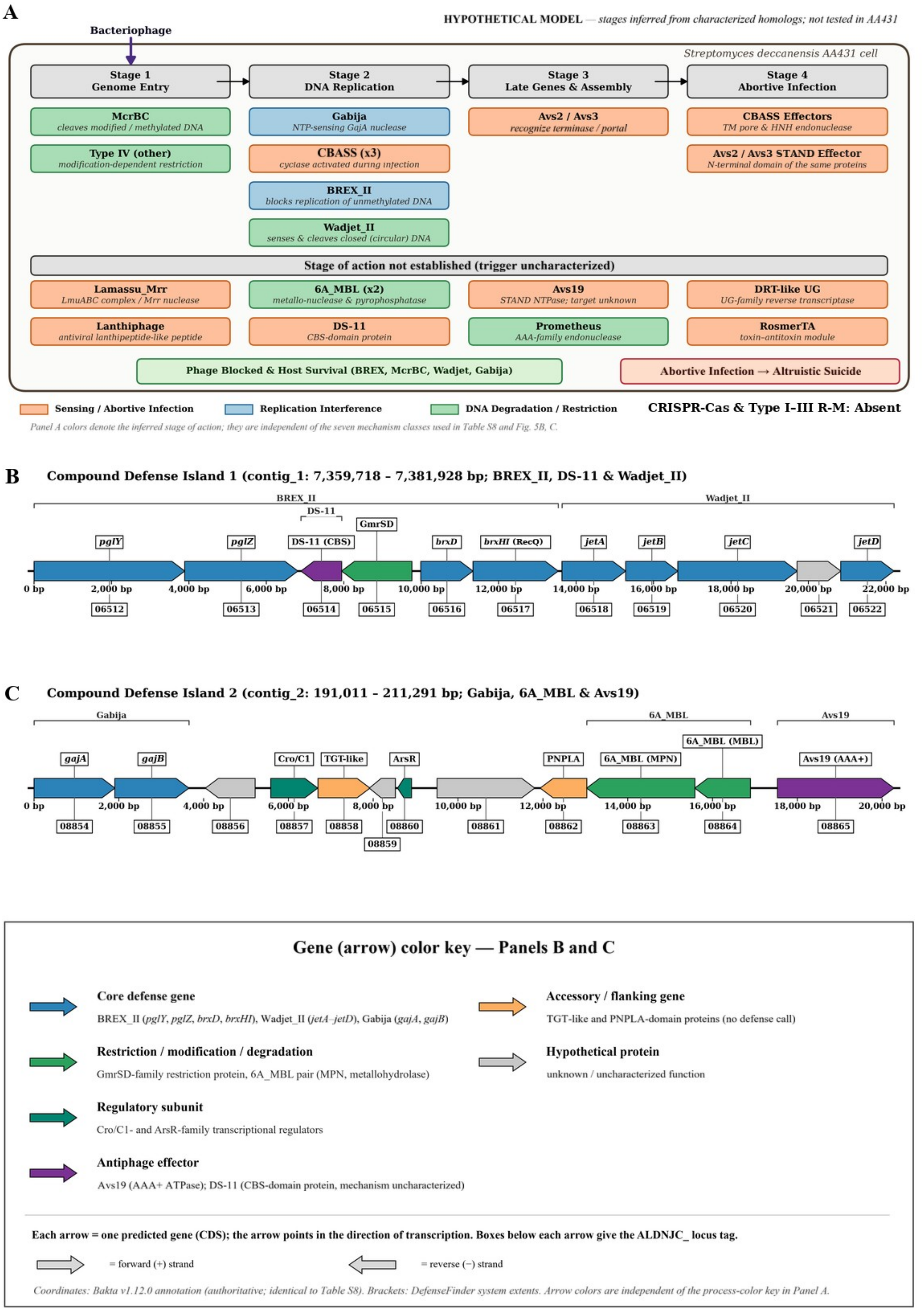
Predicted antiphage defense repertoire and island architecture of *S. deccanensis* AA431. **(A)** Hypothetical overview mapping candidate AA431 defense systems onto bacteriophage infection stages: genome entry (McrBC and Type IV), DNA replication (Gabija, three CBASS loci, BREX_II, and Wadjet_II), late gene expression and assembly (Avs2/Avs3, recognizing terminase/portal), and abortive infection (CBASS effectors and the N-terminal STAND effector domains of Avs2/Avs3). Eight systems — Lamassu_Mrr, the two 6A_MBL loci, Avs19, DRT-like UG23_NUDIX, Lanthiphage, DS-11, Prometheus and RosmerTA — are shown separately because their stage of action is not established. Classical CRISPR-Cas and Type I–III R-M systems are absent. **(B)** Compound Defense Island 1 (contig 1: 7,359,718–7,381,928 bp; ALDNJC_06512–06522), showing the BREX_II locus (*pglY, pglZ, brxD, brxHI*), the nested DS-11 (CBS-domain protein) and GmrSD-family genes, and the adjacent Wadjet_II operon (*jetA–jetD*). **(C)** Compound Defense Island 2 (contig 2: 191,011–211,291 bp; ALDNJC_08854–08865), showing Gabija (*gajA, gajB*), the 6A_MBL pair (MPN-domain protein, metallohydrolase) and Avs19. Genes are drawn to scale from the Bakta v1.12.0 annotation, with arrows pointing in the direction of transcription and positions given relative to the island start. Boxes below each arrow give the ALDNJC_ locus tag.

**Fig. 5:**
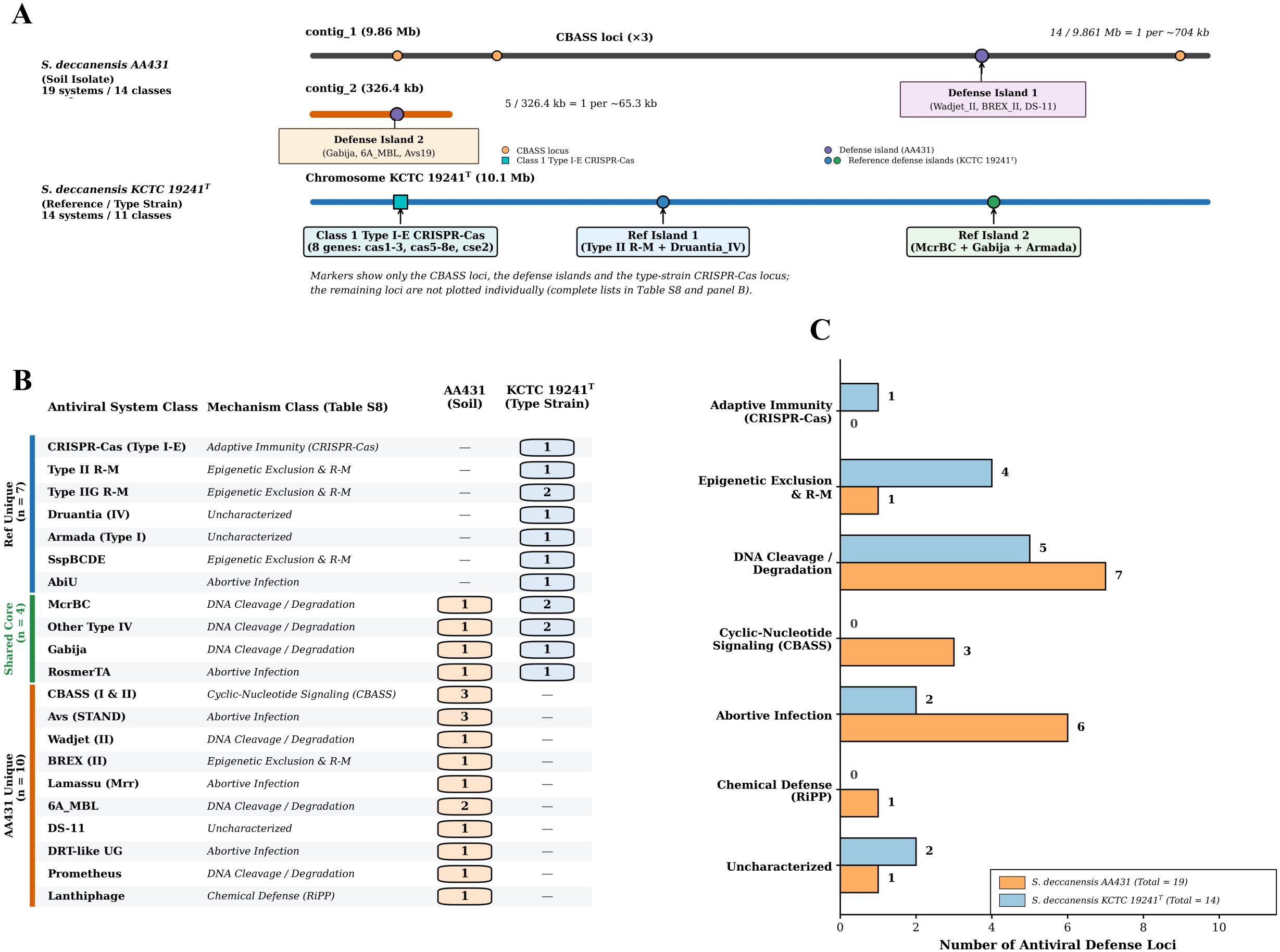
**(A)** Genome-wide map contrasting candidate defense locus distributions across isolate *S. deccanensis* AA431 (contigs 1 and 2) and the chromosome of type strain KCTC 19241□. Positions are drawn to scale from the coordinates in Table S8; markers show only the CBASS loci, the defense islands and the type-strain CRISPR-Cas locus, and the remaining loci are not plotted individually. **(B)** Matrix of antiviral system classes with their mechanism class (as in Table S8) and copy numbers, partitioned into KCTC 19241□-unique (n = 7), shared core (n = 4) and AA431-unique (n = 10) systems. **(C)** Counts of candidate defense systems across the seven mechanism classes used in Table S8 and panel B: Adaptive Immunity (CRISPR-Cas), Epigenetic Exclusion & R-M, DNA Cleavage / Degradation, Cyclic-Nucleotide Signaling (CBASS), Abortive Infection, Chemical Defense (RiPP) and Uncharacterized.

Three of the 19 loci - CBASS_I_TM (21.1 kb; ALDNJC_08408 and ALDNJC_08427, separated by 18 intervening genes, ALDNJC_08409–08426, overlapping BGC Region 1.32), UG23_NUDIX (24.6 kb; ALDNJC_06543 and ALDNJC_06567), and Lamassu_Mrr (29.9 kb; ALDNJC_08787, ALDNJC_08809, and ALDNJC_08811, encompassing the 6A_MBL_1 locus) were spatially separated across 21.1–29.9 kb with intervening non-defense genes.

Thirteen loci occurred as solitary units, whereas six were co-localized in two compound defense islands (Fig. 4B, C). Compound Defense Island 1 (contig 1: 7,359,718–7,381,928 bp; 22.2 kb; ALDNJC_06512–06522) contains partial BREX_II (*Pgl*-type) locus (wholeness = 0.67; *pglY*, *pglZ*, *brxD* and *brxHI*; ALDNJC_06512–06513 and 06516–06517). A single-gene DS-11 system (ALDNJC_06514) and a GmrSD-family Type IV restriction-like gene (ALDNJC_06515; not called by DefenseFinder) are nested within this locus between *pglZ* and *brxD*. The BREX_II locus is followed directly by a complete Wadjet_II operon (wholeness = 1.00; *jetA*, *jetB*, *jetC* and *jetD*; ALDNJC_06518–06520 and 06522), with a hypothetical ORF (ALDNJC_06521) between *jetC* and *jetD*. The BREX_II and Wadjet_II loci are adjacent on contig 1 but share no genes: brxHI ends at 7,373,256 bp, and *jetA* begins at 7,373,353 bp. The DefenseFinder BREX_II call is incomplete (wholeness = 0.67), as homologues of the two remaining core genes—*pglW* (ALDNJC_06490) and an adenine-specific *pglX*-like methyltransferase (ALDNJC_06491)—are located 19.4 kb upstream (7,331,954–7,340,334 bp), outside the predicted locus. Because the methyltransferase was separated from the remaining cluster components, this region was described as a partial, split BREX_II-like candidate rather than an intact epigenetic-exclusion system. Compound Defense Island 2 (contig 2: 191,011–211,291 bp; 20.3 kb; ALDNJC_08854– 08865) contains a complete Gabija system (*gajA* and *gajB*_2; ALDNJC_08854–08855), a 6A_MBL pair (an MPN-domain protein and a metallohydrolase; ALDNJC_08863–08864) and Avs19 (ALDNJC_08865). The 6A_MBL_2 and Avs19 systems are separated from Gabija by seven genes without a defense call (ALDNJC_08856–08862: hypothetical proteins, Cro/C1- and ArsR-family regulators, a TGT-like protein and a PNPLA-domain protein).

ISEScan identified 23 complete insertion sequences (IS) spanning 31,607 bp (0.31% of the 10.19 Mbp assembly) (Table S9). On contig 1, IS elements comprised IS5 (9 copies; 10,954 bp), IS1380 (5 copies; 8,324 bp), IS200/IS605 (5 copies; 4,681 bp), IS21 (2 copies; 4,262 bp), and ISL3 (1 copy; 1,703 bp), whereas contig 2 contained a single IS110 element (1,683 bp).

Prophage screening of the *Streptomyces deccanensis* AA431 genome with VirSorter2 identified four putative prophage regions on contig 1 ranging from 16.05 to 92.23 kb (scores 0.853–0.907; 2–8 viral hallmark genes) (Table S10). These include prophage 1 at 2,518,319–2,572,678 bp (54.36 kb, encompassing BGC Region 1.15), prophage 2 at 5,463,110–5,514,245 bp (51.14 kb, overlapping BGC Region 1.21), prophage 3 at 6,687,425–6,779,654 bp (92.23 kb), and prophage 4 at 7,516,383–7,532,427 bp (16.05 kb).

Complementary analysis using VIBRANT independently validated three of these loci as lysogenic prophages after boundary refinement: prophage 1 (48.31 kb, medium quality), prophage 3 (55.60 kb, low quality), and prophage 4 (16.68 kb, low quality). All four regions were classified within the class Caudoviricetes (realm Duplodnaviria; phylum Uroviricota), encoding 13–76 predicted proteins including structural hallmark genes (terminase, portal, capsid, and tail proteins), XRE-family regulators and a Holliday-junction resolvase.

### TnpB OMEGA Systems (Transposon Associated)

Five transposon-associated *tnpB* endonuclease loci were identified on contig 1 within IS200/IS605 family elements, comprising four full-length coding sequences and one truncated pseudogene (Fig. S3; Table S11). The four full-length *tnpB* loci were ALDNJC_05024 (5,686,023–5,687,222 bp; IS200/IS605 cluster _96), ALDNJC_05102 (5,761,656–5,762,828 bp; cluster _144), ALDNJC_06444 (7,275,314–7,276,519 bp; cluster _96), and ALDNJC_07845 (8,856,011– 8,857,216 bp; cluster _144).

Pairwise sequence identity, domain architecture, and catalytic-triad analyses partitioned the paralogues into two distinct groups (Fig. S3B–D). Group A (IS200/IS605_96) comprised ALDNJC_05024 and ALDNJC_06444 (49.4% pairwise amino-acid identity), both retaining the conserved RuvC-I, RuvC-II, and RuvC-III catalytic triad (D-E-D), whereas a fifth locus (ALDNJC_05240; 5,917,052–5,917,840 bp; 42.9% and 53.6% identity to ALDNJC_05024 and ALDNJC_06444, respectively) encoded a C-terminally truncated pseudogene (262 aa) lacking the C-terminal zinc-finger domain and carrying an inactivating D→G substitution in RuvC-III.

Group B (IS200/IS605_144) comprised ALDNJC_05102 and ALDNJC_07845 (61.6% identity), which also preserved the canonical D-E-D active-site residues. To assess whether the right-end (RE) flank of ALDNJC_05024 harboured a stably folding non-coding region consistent with a candidate transposon-associated ωRNA, we evaluated the 323 nt non-coding region immediately downstream of ALDNJC_05024 using RNAfold (v2.6.4) (Lorenz et al. 2011). This region adopted a predicted secondary structure comprising a 5′ stem-loop scaffold and a 3′ single-stranded segment (minimum free energy ΔG = −172.3 kcal/mol; 69.0% G+C content) (Fig. S3E). Given the high G+C content of this region, it was reported as a preliminary secondary-structure prediction rather than confirmation of a functional ωRNA.

Genomic neighborhood inspection showed that ALDNJC_05024 lacks an adjacent *tnpA* transposase gene and is integrated downstream of *msiK* (encoding an ABC transporter ATP-binding protein), immediately adjacent to a tRNA-Thr locus (ALDNJC_05025) and a HEPN-domain ribonuclease gene (ALDNJC_05026) (Fig. S3A). All five *tnpB* loci are confined to IS200/IS605 boundaries, indicating they remain structurally associated with transposable elements; additionally, the juxtaposition of a non-autonomous *tnpB* locus with a HEPN-domain gene mirrors genomic architectures previously linked to *tnpB* domestication in prokaryotes (Anantharaman et al. 2013; Altae-Tran et al. 2023).

### Comparison of Predicted Functional Repertoires Between Strain AA431 and Type Strain KCTC 19241□

Parallel re-annotation and genome comparison between *S. deccanensis* AA431 (10.19 Mbp) and type strain KCTC 19241□ (GCF_022385335.1; NZ_CP092431.1; 10.10 Mbp) revealed strain-specific differences in secondary metabolism, CAZyme counts, and predicted antiviral defenses. antiSMASH predicted 33 BGCs in AA431 compared with 31 BGCs in KCTC 19241□ (Fig. 2A– B). Both strains shared conserved clusters for geosmin, hopene, desferrioxamin B, rotihibin A, and polyketides.

Strain-specific differences included the presence of the citrulassin D lasso peptide cluster (Region 1.21; 22.5 kb) and an expanded streptoseomycin T1PKS locus (Region 1.5; 100.64 kb vs. 65.4 kb) in AA431, whereas KCTC 19241□ encoded a bottromycin RiPP cluster (20.9 kb) absent from AA431.

Comparative dbCAN3 analysis showed that the CAZyme repertoire of AA431 (353 genes) is closely conserved with that of the type strain KCTC 19241□ (358 genes) (Fig. 3A). KCTC 19241□ encoded 193 GHs (53.9%), 77 GTs (21.5%), 31 CEs (8.7%), 20 AAs (5.6%), 20 PLs (5.6%), and 17 non-catalytic CBM proteins (4.7%), with 78 total CBM domains (61 appended to catalytic CAZyme domains and 17 in proteins lacking a catalytic CAZyme domain). Across major CAZy families (Fig. 3C), both strains carried identical or nearly identical domain counts for GT2 (27 vs. 27), GT4 (23 vs. 22), CBM13 (19 vs. 21), GH43 (18 domains across 16 genes in both strains), GH13 (17 vs. 17), CBM2 (13 vs. 13), GH23 (12 vs. 11), CE4 (10 vs. 12), GH3 (9 vs. 8), CBM50 (8 vs. 7), GH2 (7 vs. 7), PL1 (7 vs. 7), CBM42 (6 vs. 6), CBM48 (5 vs. 5), and GH18 (4 vs. 4). By dbCAN3-sub substrate category (Fig. 3B), KCTC 19241□ encoded 112 plant-cell-wall-targeting loci (31.3% vs. 34.0% in AA431), 20 host/eukaryotic glycan-active loci (5.6% vs. 6.5%), 16 chitin/fungal-cell-wall loci (4.5% vs. 5.1%), 15 starch/α-glucan loci (4.2% vs. 4.2%), and 11 bacterial envelope/peptidoglycan loci (3.1% vs. 3.1%), alongside 184 unassigned loci (51.4% vs. 47.3%).

The most pronounced genomic divergence lies in the antiviral defensomes. AA431 encoded 19 defense loci of 14 system types, compared with 14 loci of 11 types in KCTC 19241□ (Fig. 5). Counting only complete systems (wholeness = 1.00), AA431 encoded 12 and KCTC 19241□ encoded 7.

Both strains were classified using the same seven-class mechanistic framework applied in Fig. 5B, C, six of which are represented among the AA431 loci listed in Table S8 (adaptive immunity is absent from AA431). AA431 and KCTC 19241□ encoded 7 and 5 DNA cleavage/degradation loci, respectively (AA431: Wadjet_II, Gabija, McrBC, Other_Type_IV, Prometheus and two 6A_MBL; KCTC 19241□ : Gabija, two McrBC and two Other_Type_IV). KCTC 19241□ carried an intact Type I-E CRISPR-Cas system (cas1–3, cas5–8e, cse2) and four epigenetic exclusion & R-M systems (one Type II and two Type IIG R-M systems, and SspBCDE). AA431 lacked CRISPR-Cas and classical R-M; its only member of that class was BREX_II. AA431 instead encoded six abortive-infection systems (Avs2, Avs3, Avs19, Lamassu_Mrr, DRT-like UG23_NUDIX and RosmerTA), compared with two in KCTC 19241□ (AbiU and RosmerTA). It also predicted three CBASS loci and a Lanthiphage chemical-defense cluster, both of which are absent from KCTC 19241□. DS-11 (AA431) and Druantia_IV and Armada_Type_I (KCTC 19241□) have no characterized mechanism.

## Discussion

Members of the genus *Streptomyces* have large, G+C-rich linear chromosomes that encode extensive biosynthetic, regulatory, and transport machinery supporting saprophytic and rhizosphere lifestyles (Bérdy 2005; Hopwood 2007; Barka et al. 2016). Here, we generated a high-quality hybrid genome assembly of *S. deccanensis* AA431 (10.19 Mbp; 71.03% G+C), comprising two contigs, consistent with typical soil *Streptomyces* genome sizes (8–12 Mbp) (Bentley et al. 2002; Ohnishi et al. 2008). Whole-genome relatedness indices (dDDH = 85.6%; ANIb = 97.7%) unambiguously assign AA431 to *S. deccanensis* (Chun et al. 2018).

At the functional level, AA431 encodes a large complement of transcriptional regulators (COG [K] = 1,043 CDS, including TetR, GntR, and sigma factors) and putative transmembrane transporters (1,391 CDS; 15.66% of the proteome), consistent with the expanded regulatory and transport repertoires typically observed in soil-dwelling *Streptomyces* to coordinate differentiation, nutrient scavenging, and metabolite export (Méndez and Salas 2001; Romero-Rodríguez et al. 2015).

*In silico* CAZyme and substrate profiling indicate that *S. deccanensis* AA431 possesses an extensive enzymatic repertoire for carbohydrate turnover, dominated by glycoside hydrolases (54.7% of all predicted CAZymes) and modular enzymes carrying accessory carbohydrate-binding modules (59 of 75 CBM domains). Nearly two-thirds of the substrate-assigned enzymes (120 of 187 loci) target plant cell wall polysaccharides, most notably xylan (41 loci), cellulose (18), pectin (16), and arabinan (10), supported by abundant GH43, GH3, PL1, CBM2, CBM13, and CBM42 domains. In parallel, 18 chitin- and fungal-cell-wall-associated loci (including GH18 and CBM50) and 11 bacterial envelope/peptidoglycan-targeting loci (including GH23) indicate potential to degrade fungal and bacterial cell wall polymers in soil microhabitats.

Whether these enzymes contribute to antagonistic activity in *S. deccanensis* remains to be tested, as previously reported antifungal activity against *Colletotrichum gloeosporioides* in strain QY-3 was attributed to culture-filtrate metabolites rather than cell-wall hydrolases (Gu et al. 2020).

Genome mining revealed 33 BGCs in AA431, reflecting substantial specialized metabolic potential. Several loci typical of streptomycetes were conserved, including clusters predicted to produce volatile terpenes geosmin (Region 1.14) and 2-methylisoborneol (Region 1.4), compounds that facilitate arthropod-mediated spore dispersal (Becher et al. 2020). Additional conserved pathways encode membrane-stabilizing hopanoid lipids (Region 1.8; Sáenz et al. 2015), the osmoprotectant ectoine (Region 1.25; Bursy et al. 2008), and the light-protective carotenoid isorenieratene (Region 1.2) (Takano et al. 2005). AA431 also encodes multiple siderophore loci, namely desferrioxamin B (Region 1.22), scabichelin (Region 1.33) (Kodani et al. 2013), peucechelin (Region 1.32), and two uncharacterized NI-siderophores, consistent with intense iron competition in soil communities (van der Meij et al. 2017). In addition, AA431 carries clusters related to the lasso peptide citrulassin D (Region 1.21) (Tietz et al. 2017) and the polycyclic tetramate macrolactam clifednamide A (Region 1.7), alongside 14 orphan singletons in the BiG-SCAPE network (Zdouc et al. 2025) and several NRPS A domains with divergent Stachelhaus codes that represent priorities for chemical isolation.

Both AA431 (Region 1.29) and type strain KCTC 19241□ encode an intact rotihibin A (*rth*) BGC containing pathway-specific regulatory elements, ABC transporters, and rare TTA codons suggestive of *bldA*-dependent developmental control. Rotihibin A is a lipopeptide inhibitor of eukaryotic Target of Rapamycin (TOR) kinase known to suppress root elongation in seedlings (Fukuchi et al. 1995; Halder et al. 2018; Planckaert et al. 2021). AA431 exhibits a notable predicted antiviral defense architecture characterized by the absence of canonical CRISPR-Cas and classical R-M systems alongside 19 candidate innate defense loci (12 complete systems), including two multi-gene islands (Island 1 on contig 1 and Island 2 on contig 2) and multiple predicted abortive-infection and CBASS modules (Doron et al. 2018; Bernheim and Sorek 2020; Millman et al. 2020; Tesson et al. 2022). AA431 also encodes five IS200/IS605-associated *tnpB* loci. These comprise four full-length paralogues that retain the RuvC-like catalytic triad (D–E–D across motifs RuvC-I, RuvC-II, and RuvC-III) and one truncated pseudogene (Altae-Tran et al. 2021; Karvelis et al. 2021). Notably, the non-autonomous *tnpB* locus ALDNJC_05024 lacks an adjacent *tnpA* transposase and sits beside a tRNA-Thr hotspot and a HEPN-domain ribonuclease gene, a genomic context reminiscent of *tnpB*-derived systems that have been co-opted for host defense (Anantharaman et al. 2013; Koonin and Makarova 2019; Altae-Tran et al. 2023; Nakagawa et al. 2023). Meanwhile, the low overall insertion sequence burden (0.31%) and four lytically incomplete prophage remnants suggest restrained proliferation of mobile elements (Siguier et al. 2014; Bobay and Ochman 2018).

Comparison between AA431 and the type strain KCTC 19241□ (97.7% ANIb) illustrates intra-species genomic variation in *S. deccanensis*, consistent with observations across *Streptomyces* species, in which a conserved core genome coexists with strain-specific accessory regions (Challis and Hopwood 2003; Doroghazi et al. 2014; Crits-Christoph et al. 2018). While both strains share core nutrient-mobilization markers and conserved BGCs (including desferrioxamin B and rotihibin A), they diverge in accessory BGCs (e.g., citrulassin D in AA431 vs. bottromycin in KCTC 19241□) (Huo et al. 2012; Hegemann et al. 2015). Comparison with the type strain KCTC 19241□ confirms that both the CAZy class/family structure (353 vs. 358 genes) and substrate-level functional profile (120 vs. 112 plant-cell-wall loci) are conserved at the species level. Both strains retain identical counts of GH43 genes (16 loci; 18 domains), polysaccharide lyases (20 loci), and CBM2 modules (13 domains), consistent with xylan, arabinan, cellulose, and pectin depolymerization being conserved between the two available *S. deccanensis* genomes. By contrast, the predicted antiphage repertoires diverge: AA431 encodes more Abi and CBASS loci, whereas KCTC 19241□ carries a Type I-E CRISPR-Cas system and three R-M systems (Cohen et al. 2019; Makarova et al. 2020; Rousset et al. 2022). Since only two *S. deccanensis* genomes are currently available, extensive population sampling and phenotypic tests will be necessary to determine whether these variations reflect neutral accessory-gene turnover or adaptation to the soil environment.

## Conclusion

We report a high-quality, two-contig hybrid genome assembly (contig 1 and contig 2; 10.19 Mbp; 100% CheckM2 completeness) of *S. deccanensis* AA431, confirmed at the species level by dDDH (85.6%) and ANIb (97.7%) against type strain KCTC 19241□. This assembly substantially expands the genomic data available for *S. deccanensis* and provides a curated structural and functional annotation baseline.

The two genomes share a similar set of carbohydrate-active enzymes, including enzymes predicted to act on plant cell wall polysaccharides, and BGCs for geosmin, hopene, desferrioxamin B and rotihibin A. However, the two strains differ in several respects. AA431 carries a citrulassin D-like lasso peptide cluster but lacks the bottromycin cluster of the type strain, and 14 of its 33 BGCs have no match among experimentally characterized clusters in MIBiG 4.0. Predicted antiphage defense also differs: AA431 lacks CRISPR-Cas and classical restriction–modification systems but carries 19 candidate innate defense loci, including two defense islands, whereas KCTC 19241□ encodes a Type I-E CRISPR-Cas system. AA431 also carries five IS200/IS605-associated *tnpB* genes, one of them next to a HEPN-domain ribonuclease gene. All of these traits are sequence-based predictions. Metabolite profiling, phage-challenge assays and plant-interaction experiments are needed to test them, and more *S. deccanensis* genomes will be required to establish how much of this variation is typical of the species.

## Data availability

The whole-genome shotgun assembly of *Streptomyces deccanensis* AA431 has been deposited in the National Center for Biotechnology Information (NCBI) under accession JCESQB000000000 (version described in this paper: JCESQB010000000). The project is registered under BioProject accession PRJNA1534194 and BioSample accession SAMN63434871. Raw sequencing reads have been deposited in the NCBI Sequence Read Archive (SRA) under experiment accessions SRX35385215 (Oxford Nanopore Technologies, PromethION) and SRX35385216 (Illumina, NextSeq 2000). The culture strain has been submitted to the Microbial Type Culture Collection (MTCC), Chandigarh, under strain ID MTCC 14225.

## Acknowledgements

The authors thank Dr. Souvik Maiti, Director, CSIR-IGIB, for his support and guidance during the work. The authors also thank Dr Pratima Verma and Prashanth for their help in strain isolation and DNA isolation.

## Funding

This work was funded by the Council of Scientific and Industrial Research (CSIR) grant “A comprehensive approach to address antimicrobial resistance (AMR)”, MMP075202, to R.S.

## Contributions

S.K., literature mining, data analysis, interpretation, writing the original draft, and editing; A.M., genome sequencing and assembly, and manuscript editing; R.S., funding acquisition, supervision, analysis, writing, and editing. All authors read and approved the final manuscript.

## Ethical approval

Not applicable

## Consent to participate

Not applicable.

## Consent to publish

Not applicable.

## Competing interests

The authors declare no competing interests.

## AI Declaration

During the preparation of this work, the authors used Claude Opus 5 to improve the language. After using this tool, the authors reviewed and edited the content as needed and take full responsibility for the publication’s content.

## Notes

### Competing Interest Statement

The authors have declared no competing interest.

