## Supplemental figures for "Genome mining predicts diverse antiphage defense systems and biosynthetic gene clusters in *Streptomyces deccanensis* AA431"

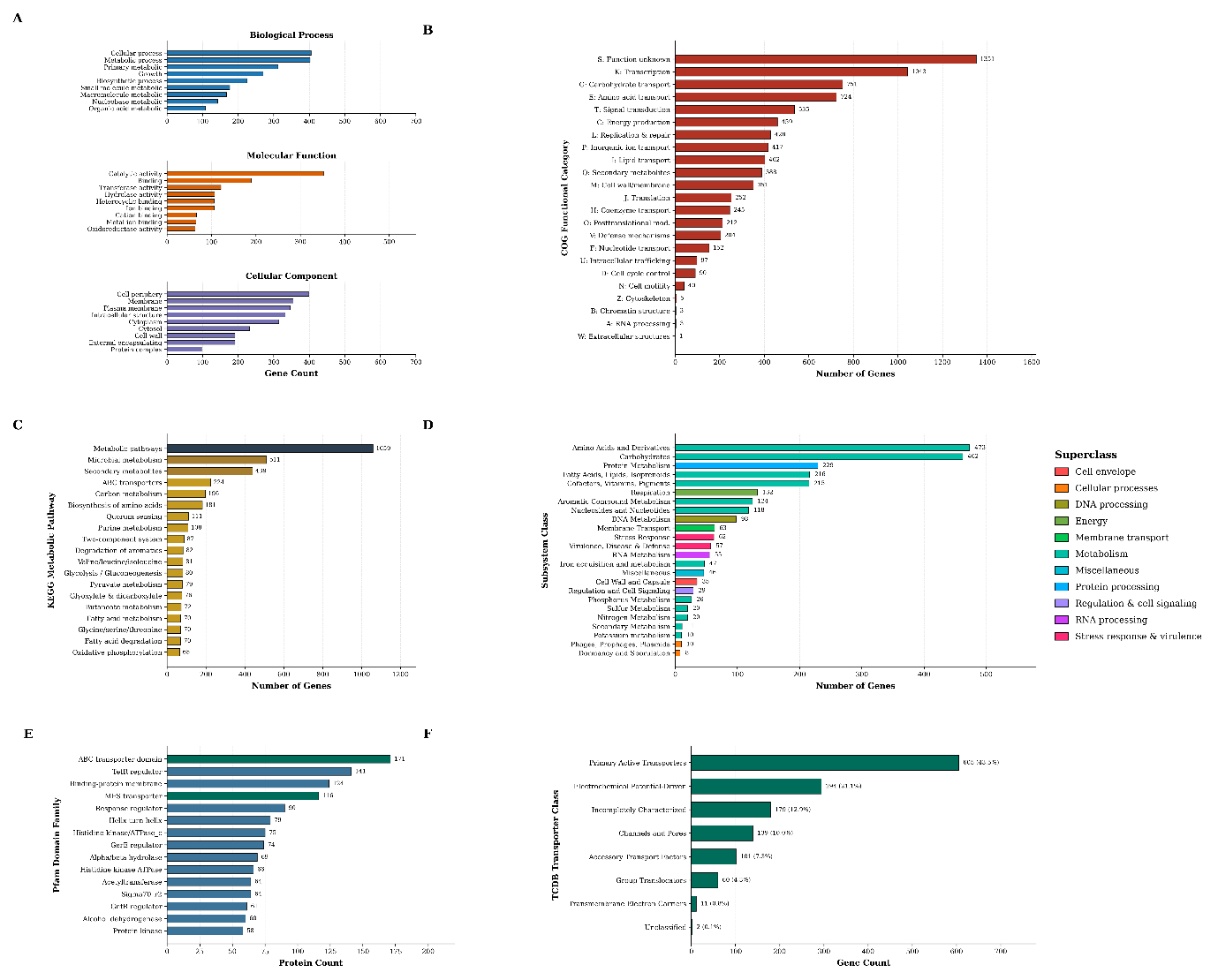

**Fig. S1:** Functional genomic annotation and transporter profiling of *Streptomyces deccanensis* AA431. **(A)** Curated/non-electronic Gene Ontology (GO) term distribution across Biological Process, Molecular Function, and Cellular Component categories. **(B)** Distribution of coding sequences across COG functional categories, dominated by unknown function (S), transcription (K), carbohydrate transport and metabolism (G), and amino acid transport and metabolism (E). **(C)** Top KEGG metabolic pathways assigned via eggNOG-mapper v2.1.14 against eggNOG v5.0, led by general metabolic pathways (1,059 CDS), secondary metabolite biosynthesis (439 CDS), and ABC transporters (224 CDS). **(D)** RAST subsystem classification colored by functional superclass. **(E)** Most abundant Pfam protein domain families predicted across the proteome, highlighting ABC transporter domains, TetR transcriptional regulators, binding-protein-dependent membrane components, and MFS transporters. **(F)** Classification of predicted membrane transport proteins by TCDB transporter class, showing gene counts and relative percentages.

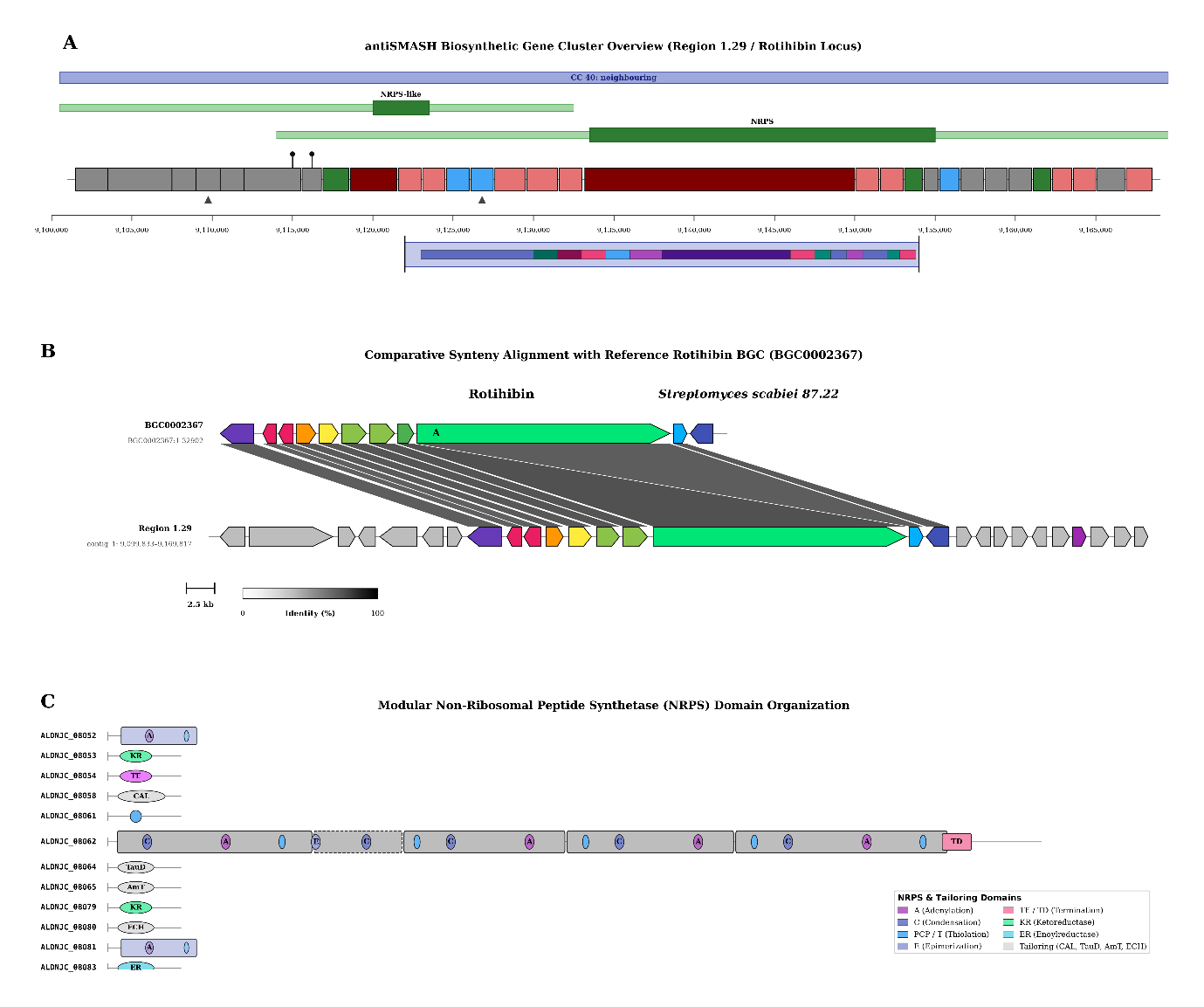

**Fig. S2:** Genomic architecture, synteny, and domain organization of the rotihibin biosynthetic gene cluster (Region 1.29). **(A)** Organisation of the predicted rotihibin A (*rth*) biosynthetic gene cluster (Region 1.29; coordinates 9,099,833–9,169,817 bp on contig 1) in *Streptomyces deccanensis* AA431, highlighting the NRPS-like and main NRPS core regions (green bars) and predicted gene functions (dark red, core biosynthetic; light red, additional biosynthetic; blue, transport; green, regulatory; gray, other). **(B)** Synteny alignment between the reference rotihibin BGC from *Streptomyces scabiei* 87.22 (BGC0002367; top) and Region 1.29 (contig_1: 9,099,833–9,169,817 bp; bottom). Colored arrows represent homologous biosynthetic genes (gray, flanking genes), with connecting bands shaded by sequence identity (0–100%). **(C)** Modular domain organization of the primary NRPS (ALDNJC_08062) and associated tailoring/accessory enzymes (ALDNJC_08052–ALDNJC_08083). Domains are color-coded per the legend: adenylation (A), condensation (C), peptidyl carrier protein/thiolation (PCP/T), epimerization (E), termination (TE/TD), ketoreductase (KR), enoylreductase (ER), and tailoring enzymes (CAL, TauD, AmT, ECH).

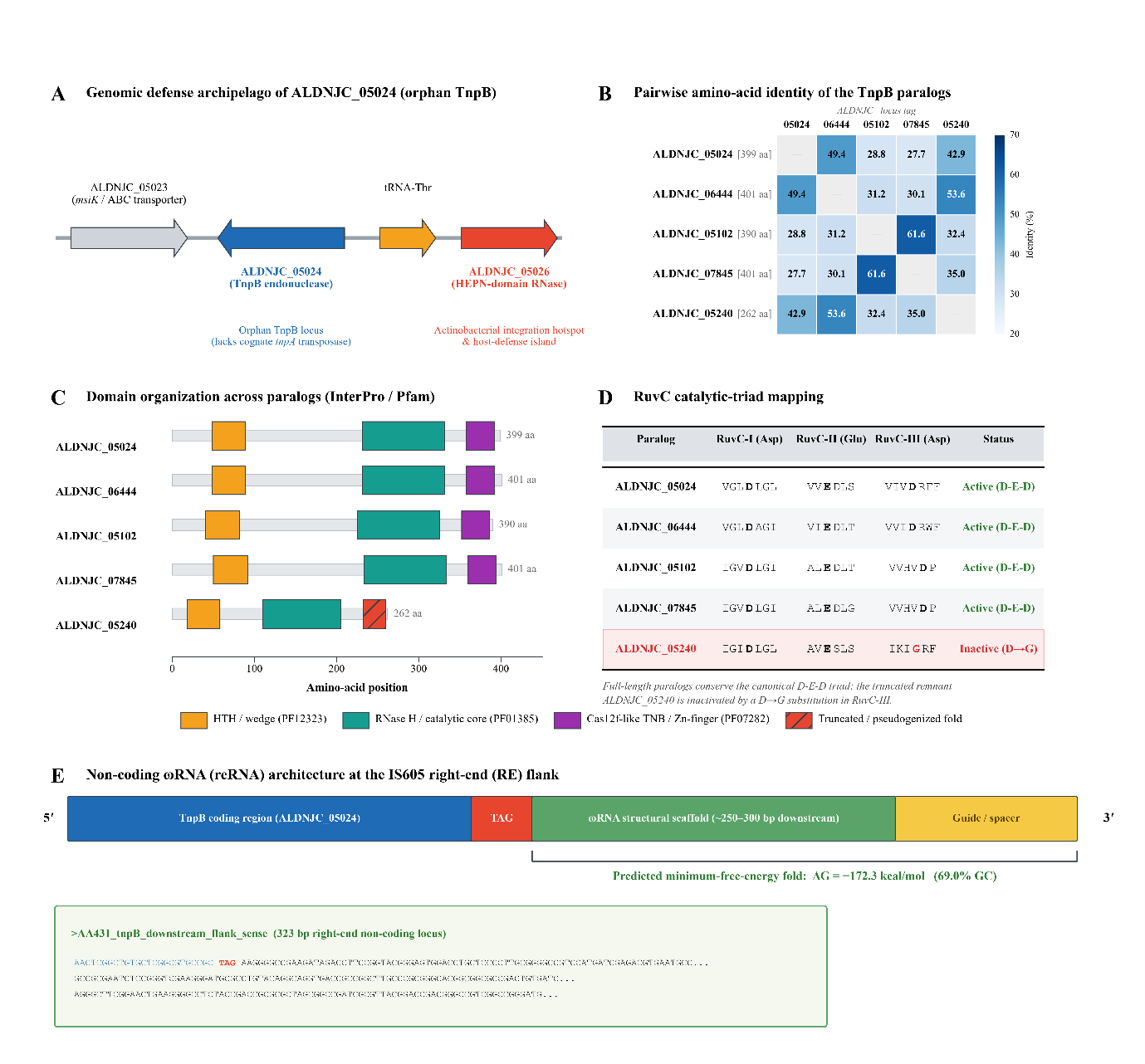

**Fig. S3:** Integrated genomic, phylogenetic, structural, and functional characterization of the AA431 TnpB system. **(A)** Genomic context of the orphan TnpB endonuclease locus (ALDNJC_05024), localized downstream of an ATP-binding protein (*msiK*) and adjacent to a tRNA-Thr insertion hotspot encoding a HEPN-domain ribonuclease gene. **(B)** Pairwise amino-acid identity matrix (%) of the five identified TnpB paralogs (protein lengths shown in brackets), which partitions the four full-length paralogs into two distinct sequence-identity groups (ALDNJC_05024/ALDNJC_06444 at 49.4% identity, and ALDNJC_05102/ALDNJC_07845 at 61.6% identity; inter-group identity 27.7–31.2%), with the truncated pseudogene remnant ALDNJC_05240 (262 aa) sharing highest identity with the first group (42.9–53.6%). (**C)** Pfam/InterPro domain architectures highlighting conserved HTH/wedge (PF12323), RNase H-like catalytic core (PF01385), and Cas12f-like zinc-finger TNB domains (PF07282), with C-terminal truncation in ALDNJC_05240. **(D)** Multiple sequence alignment of RuvC catalytic motifs (RuvC-I, RuvC-II, and RuvC-III), confirming conservation of the canonical catalytic triad (D-E-D) across full-length paralogs and catalytic inactivation (D to G) in the remnant pseudogene. **(E)** Non-coding omega RNA organization downstream of the ALDNJC_05024 stop codon (TAG), showing predicted secondary-structure scaffold stability (Delta G = -172.3 kcal/mol, 69.0 % GC), and terminal guide/spacer segment.
