## Supplementary material for "Genome mining predicts diverse antiphage defense systems and biosynthetic gene clusters in *Streptomyces deccanensis* AA431": Supplemetal tables

**Supplementary Tables**

**Table S1: Genome assembly of isolate *Streptomyces deccanensis* AA431**

| **Feature** | **Value** |
| --- | --- |
| Length (bp) | 10,187,481 |
| Raw reads (Nanopore/Illumina) | 158,495/4,859,842 |
| Mean read length (Nanopore/Illumina) | 11,823/301 |
| Trimmed Illumina Reads | 4,634,820 |
| GC Content (%) | 71.03 |
| Contigs | 2 |
| N50 | 9,861,038 |
| L50 | 1 |
| Gaps | 0 |
| Completeness (%) | 100 |
| Contamination (%) | 0.06 |
| Mean Coverage (Nanopore/Illumina) | 184×/137× |
| Contig 1 length (bp) | 9,861,038 |
| Contig 2 length (bp) | 326,443 |

**Table S2: Structural genome annotation summary of isolate *Streptomyces deccanensis* AA431**

| **Feature** | **Value** |
| --- | --- |
| Total Protein-Coding Sequences (CDS) | 8,879 |
| Coding Density (%) | 87.8% |
| Transfer RNAs (tRNAs) | 73 |
| Ribosomal RNAs (rRNAs) | 18 |
| Transfer-messenger RNAs (tmRNAs) | 1 |
| Non-coding RNA Regions | 18 |
| CRISPR Arrays | 0 |
| Origins of Replication (oriC) | 1 |
| Pseudogenes | 186 |
| Hypothetical Proteins | 1,439 |
| Total Complete IS Elements | 22 copies |
| Total IS Genomic Coverage | 31,607 bp (0.31%) |
| Dominant IS Families | IS5 (9 copies), IS1380 (5 copies) |
| Detected Prophage Regions | 4 partial dsDNA phage regions |

**Table S3: Functional genome annotation summary of isolate *Streptomyces deccanensis* AA431**

| **Feature** | **Value** |
| --- | --- |
| Total genes | 8,879 |
| Total unique annotated genes | 728 |
| **Orthology profile** | |
| Genes in orthogroups | 8,209 (92.45%) |
| Unassigned genes | 670 (7.55%) |
| **Gene Ontology (GO): Biological Process** | |
| Biological processes | 581 (79.8%) |
| Cellular processes | 405 (55.6%) |
| Metabolic processes | 402 (55.2%) |
| **Gene Ontology (GO): Molecular Function** | |
| Catalytic activity | 352 (48.4%) |
| Binding functions | 189 (26.0%) |
| Transferase activity | 121 (16.6%) |
| **Gene Ontology (GO): Cellular Component** | |
| Cellular components | 563 (77.3%) |
| Cell periphery | 399 (54.8%) |
| Plasma membrane | 355 (48.8%) |

**Table S4. Pairwise digital DNA–DNA hybridization (dDDH) and average nucleotide identity (ANIb) comparisons of *Streptomyces deccanensis* AA431 (query) against type-strain genomes (subject) using TYGS and JSpeciesWS**

| **Subject strain** | **dDDH**  **(d4, %)** | **C.I. (d4, %)** | **G+C content difference (%)** | **ANIb (%)** |
| --- | --- | --- | --- | --- |
| *Streptomyces deccanensis* KCTC 19241^T^ | 85.6 | 82.9 - 87.9 | 0.10 | 97.7 |
| *Streptomyces caniscabiei* NE06-02D^T^ | 49.4 | 46.8 - 52.0 | 0.25 | 93.0 |
| *Streptomyces gottesmaniae* DSM 3412^T^ | 46.8 | 44.2 - 49.4 | 0.03 | 91.1 |
| *Streptomyces akebiae* MG28^T^ | 46.7 | 44.1 - 49.3 | 0.15 | 91.1 |
| *Streptomyces griseiscabiei* NRRL B-2795^T^ | 37.6 | 35.1 - 40.1 | 0.35 | 87.6 |
| *Streptomyces phaeolivaceus* GY16^T^ | 37.4 | 35.0 - 39.9 | 0.17 | 87.0 |
| *Streptomyces stelliscabiei* DSM 41803^T^ | 36.4 | 33.9 - 38.9 | 0.07 | 87.5 |
| *Streptomyces bottropensis* ATCC 25435^T^ | 36.3 | 33.9 - 38.8 | 0.21 | 86.2 |
| *Streptomyces scabiei* NCPPB 4066^T^ | 35.2 | 32.8 - 37.8 | 0.53 | 87.0 |
| *Streptomyces adelaidensis* CAP261^T^ | 33.9 | 31.4 - 36.4 | 0.45 | 86.3 |
| *Streptomyces shaanxiensis* JCM 16925^T^ | 25.8 | 23.4 - 28.3 | 0.27 | 80.9 |
| *Streptomyces mirabilis* JCM 4551^T^ | 25.5 | 23.2 - 28.0 | 0.75 | 80.0 |
| *Streptomyces phaeofaciens* JCM 4125^T^ | 25.3 | 22.9 - 27.7 | 0.75 | 80.4 |
| *Streptomyces fructofermentans* JCM 4956^T^ | 25.2 | 22.8 - 27.6 | 1.38 | 80.4 |

**Table S5: Predicted secondary metabolite biosynthetic gene clusters (BGCs) in the genome of *Streptomyces deccanensis* AA431**

| **Region ID** | **Replicon** | **Start (bp)** | **Stop (bp)** | **Span (kb)** | **antiSMASH Cluster Type** | **Most Similar Known MIBiG Cluster** | **Similarity Confidence** | **MIBiG Product Class** |
| --- | --- | --- | --- | --- | --- | --- | --- | --- |
| Region 1.1 | contig_1 | 82,286 | 139,029 | 56.74 | NRPS-like, betalactone | None (orphan) | - | - |
| Region 1.2 | contig_1 | 226,775 | 257,011 | 30.24 | Terpene | Isorenieratene | 0.85 | Terpene |
| Region 1.3 | contig_1 | 547,429 | 575,108 | 27.68 | Lanthipeptide-class-iii, RiPP-like | Informatipeptin | 0.77 | Ribosomal: RiPP:Lanthipeptide |
| Region 1.4 | contig_1 | 714,417 | 735,790 | 21.37 | Terpene | 2-Methylisoborneol | 0.85 | Terpene |
| Region 1.5 | contig_1 | 801,355 | 901,995 | 100.64 | T1PKS, lanthipeptide-class-iv | Streptoseomycin | 0.45 | PKS |
| Region 1.6 | contig_1 | 1,007,448 | 1,084,550 | 77.10 | NRPS, T1PKS | None (orphan) | - | - |
| Region 1.7 | contig_1 | 1,245,103 | 1,311,046 | 65.94 | Terpene, NRPS, T1PKS, hydrogen-cyanide | Clifednamide A | 0.73 | NRPS:Type I+PKS |
| Region 1.8 | contig_1 | 1,314,643 | 1,341,330 | 26.69 | Terpene | Hopene | 0.81 | Terpene |
| Region 1.9 | contig_1 | 1,710,906 | 1,735,905 | 25.00 | Lanthipeptide-class-i | None (orphan) | - | - |
| Region 1.10 | contig_1 | 1,832,835 | 1,855,644 | 22.81 | Redox-cofactor | None (orphan) | - | - |
| Region 1.11 | contig_1 | 1,928,490 | 1,960,139 | 31.65 | Betalactone | None (orphan) | - | - |
| Region 1.12 | contig_1 | 2,050,506 | 2,081,962 | 31.46 | NI-siderophore | None (orphan) | - | - |
| Region 1.13 | contig_1 | 2,376,161 | 2,411,181 | 35.02 | NAPAA | None (orphan) | - | - |
| Region 1.14 | contig_1 | 2,435,749 | 2,457,971 | 22.22 | Terpene | Geosmin | 0.85 | Terpene:Sesquiterpene |
| Region 1.15 | contig_1 | 2,550,815 | 2,562,170 | 11.36 | RiPP-like | None (orphan) | - | - |
| Region 1.16 | contig_1 | 2,655,477 | 2,677,333 | 21.86 | Terpene | None (orphan) | - | - |
| Region 1.17 | contig_1 | 2,791,316 | 2,821,253 | 29.94 | NI-siderophore | None (orphan) | - | - |
| Region 1.18 | contig_1 | 3,462,117 | 3,483,394 | 21.28 | Terpene-precursor | Pentalenolactone | 0.43 | Terpene |
| Region 1.19 | contig_1 | 4,863,451 | 4,935,975 | 72.53 | T2PKS | Spore pigment | 0.79 | PKS |
| Region 1.20 | contig_1 | 4,961,721 | 5,014,311 | 52.59 | NRPS, T1PKS | Dudomycin A | 0.65 | NRPS:Type I |
| Region 1.21 | contig_1 | 5,505,456 | 5,528,008 | 22.55 | Lassopeptide | Citrulassin D | 0.86 | Ribosomal:RiPP |
| Region 1.22 | contig_1 | 6,510,275 | 6,540,047 | 29.77 | NI-siderophore | Desferrioxamin B/desferrioxamine E | 0.85 | Other:other |
| Region 1.23 | contig_1 | 6,680,921 | 6,691,400 | 10.48 | Melanin | None (orphan) | - | - |
| Region 1.24 | contig_1 | 7,088,481 | 7,110,646 | 22.17 | Triceptide | SCO-2138 | 0.50 | Ribosomal:unmodified |
| Region 1.25 | contig_1 | 7,987,977 | 7,998,381 | 10.40 | Ectoine | Ectoine | 0.85 | Other:other |
| Region 1.26 | contig_1 | 8,249,423 | 8,283,298 | 33.88 | NAPAA | ɛ-Poly-L-lysine | 0.77 | NRPS:Type I |
| Region 1.27 | contig_1 | 8,855,072 | 8,899,574 | 44.50 | T1PKS | None (orphan) | - | - |
| Region 1.28 | contig_1 | 8,939,634 | 8,962,174 | 22.54 | Indole | Azodyrecin A/azodyrecin B/azodyrecin C | 0.50 | Other:other |
| Region 1.29 | contig_1 | 9,099,833 | 9,169,817 | 69.98 | NRPS-like, NRPS | Rotihibin A | 0.92 | NRPS:Type I |
| Region 1.30 | contig_1 | 9,241,873 | 9,263,006 | 21.13 | Terpene | None (orphan) | - | - |
| Region 1.31 | contig_1 | 9,509,770 | 9,530,390 | 20.62 | Linaridin | None (orphan) | - | - |
| Region 1.32 | contig_1 | 9,544,119 | 9,575,951 | 31.83 | NI-siderophore | Peucechelin | 0.41 | NRPS:Type I |
| Region 1.33 | contig_1 | 9,782,593 | 9,851,255 | 68.66 | NRP-metallophore, NRPS, melanin | Scabichelin | 1.25 | NRPS:Type I |

**Table S6: Non-Ribosomal Peptide Synthetase (NRPS) adenylation (A) domain substrate specificity predictions across biosynthetic gene clusters (BGCs) of *Streptomyces deccanensis* AA431**

| **BGC Region** | **Biosynthetic Type** | **Nearest MIBiG Reference** | **Locus Tag** | **Extracted Stachelhaus Sequence** | **Predicted Substrate** | **10-Amino acid Stachelhaus Identity (%)** | **8 Å Active-Site Match (%)** | **Match Quality** |
| --- | --- | --- | --- | --- | --- | --- | --- | --- |
| **Region 1.1** | NRPS-like, betalactone | Orphan cluster | Representative A-domain | GL-ATAMARK | Unassigned | N/A (gapped) | N/A | Unassigned |
| **Region 1.6** | NRPS, T1PKS | Orphan cluster | Representative A-domain | DFWNVGMVHK | L-Threonine (Thr) | 100% | 100% | Strong |
| **Region 1.7** | Terpene, NRPS, T1PKS, hydrogen cyanide | Clifednamide A | Representative A-domain | WMNGGT-LAK | Unassigned | N/A (gapped) | N/A | Unassigned |
| **Region 1.20** | NRPS, T1PKS | Dudomycin A | Representative A-domain | DARSHGLINK | L-Glutamine (Gln) | 70% | 53% | Weak |
| **Region 1.26** | NAPAA | ɛ-Poly-L-lysine | Representative A-domain | DAESIGTVVK | L-Lysine (Lys) | 90% | 71% | Moderate |
| **Region 1.29** | NRPS-like, NRPS | Rotihibin A | ctg1_7931 (ALDNJC_08052, A–PCP) | DFWSVGMVHK | L-Threonine (Thr) | 100% | 97% | Strong |
| **Region 1.29** | NRPS-like, NRPS | Rotihibin A | ctg1_7941 (ALDNJC_08062, M1) | DVWHSGSVTK | L-Citrulline (Cit) | 100% | 97% | Strong |
| **Region 1.29** | NRPS-like, NRPS | Rotihibin A | ctg1_7941 (ALDNJC_08062, M2) | DVWHVGAVDK | 2,4-Diamino  butyric acid (Dab) | 100% | 100% | Strong |
| **Region 1.29** | NRPS-like, NRPS | Rotihibin A | ctg1_7941 (ALDNJC_08062, M3) | DLTKVGEVGK | Hydroxy-Asn (OH-Asn) * | 100% | 100% | Strong |
| **Region 1.29** | NRPS-like, NRPS | Rotihibin A | ctg1_7941 (ALDNJC_08062, M4) | DMTKVGEVGK | L-Asparagine (Asn) | 100% | 97% | Strong |
| **Region 1.29** | NRPS-like, NRPS | Rotihibin A | ctg1_7960 (ALDNJC_08081, A–PCP) | AYYTSAHMLK | Unassigned | 0% | N/A | Weak |
| **Region 1.33** | NRP-metallophore, NRPS, melanin | Scabichelin | Representative A-domain | DVWILGATNK | Nδ-formyl-Nδ-hydroxy-L-ornithine (Fo-OH-Orn) | 100% | N/A | Strong |

**Table S7: Macrolide-inactivating glycosyltransferase (*mgt*) homologue detected in *Streptomyces deccanensis* AA431**

| **Contig** | **Coordinates (bp)** | **Strand** | **Resistance Gene** | **Predicted Product** | **Drug Class / Conferred Resistance** | **Reference Accession** | **Nucleotide Reference (Coverage / Identity, %)** | **Amino Acid Reference (Coverage / Identity, %)** |
| --- | --- | --- | --- | --- | --- | --- | --- | --- |
| contig_1 | 2,419,930–2,421,120 | (−) | *mgt* | Macrolide-inactivating glycosyl  transferase | Macrolides (Erythromycin,  Tylosin) | NG_047983.1 | NG_047983.1(96.73/82.64) | MDX3731166.1 (100.00/92.93) |

**Table S8: Classification of the 19 candidate antiviral defense loci in *Streptomyces deccanensis* AA431**

| **Locus ID** | **Defense System** | **Functional Mechanism** | **Chromosomal Location** | **Start (bp)** | **Stop (bp)** | **Span (bp)** | **Genes** | **Wholeness** | **GenBank Locus Tags (ALDNJC_)** |
| --- | --- | --- | --- | --- | --- | --- | --- | --- | --- |
| Locus_1 | Avs3 | Abortive Infection (STAND NTPase) | contig_1 | 779,575 | 785,286 | 5,712 | 1 | 0.50 | ALDNJC_00683 |
| Locus_2 | Avs2 | Abortive Infection (STAND NTPase) | contig_1 | 899,511 | 904,433 | 4,923 | 1 | 1.00 | ALDNJC_00750 |
| Locus_3 | CBASS_II_TM | Cyclic-Nucleotide Signaling | contig_1 | 926,817 | 930,382 | 3,566 | 3 | 0.75 | ALDNJC_00771–ALDNJC_00773 |
| Locus_4 | Lanthiphage | Chemical Defense (RiPP) | contig_1 | 1,719,374 | 1,727,019 | 7,646 | 6 | 0.86 | ALDNJC_01458–ALDNJC_01463 |
| Locus_5 | CBASS_II_HNH | Cyclic-Nucleotide Signaling | contig_1 | 2,024,196 | 2,028,243 | 4,048 | 3 | 0.75 | ALDNJC_01743–ALDNJC_01745 |
| Locus_6 | McrBC | DNA Cleavage / Degradation | contig_1 | 3,243,505 | 3,247,004 | 3,500 | 2 | 0.50 | ALDNJC_02791–ALDNJC_02792 |
| Locus_7 | RosmerTA | Abortive Infection (TA system) | contig_1 | 4,726,417 | 4,728,394 | 1,978 | 2 | 1.00 | ALDNJC_04115–ALDNJC_04116 |
| Locus_8 | Other_Type_IV | DNA Cleavage (Endonuclease) | contig_1 | 7,248,342 | 7,250,558 | 2,217 | 1 | 0.33 | ALDNJC_06424 |
| Locus_9 | Prometheus | DNA Cleavage (AAA Endonuclease) | contig_1 | 7,317,374 | 7,324,141 | 6,768 | 1 | 1.00 | ALDNJC_06485 |
| Locus_10 | BREX_II (Island 1) | Epigenetic Exclusion | contig_1 | 7,359,718 | 7,373,256 | 13,539 | 4 | 0.67 | ALDNJC_06512–06513, 06516–06517 |
| Locus_11 | DS-11 (Island 1) | Uncharacterised (CBS-domain protein) | contig_1 | 7,366,611 | 7,367,663 | 1,053 | 1 | 1.00 | ALDNJC_06514 |
| Locus_12 | Wadjet_II (Island 1) | DNA Cleavage (JetABCD) | contig_1 | 7,373,353 | 7,381,928 | 8,576 | 4 | 1.00 | ALDNJC_06518–06520, 06522 |
| Locus_13 | UG23_NUDIX | Abortive Infection (DRT-like) | contig_1 | 7,410,935 | 7,435,548 | 24,614 | 2 | 1.00 | ALDNJC_06567, ALDNJC_06543 |
| Locus_14 | CBASS_I_TM | Cyclic-Nucleotide Signaling | contig_1 | 9,547,781 | 9,568,867 | 21,087 | 2 | 1.00 | ALDNJC_08408, ALDNJC_08427 |
| Locus_15 | Lamassu_Mrr | Abortive Infection (LmuABC) | contig_2 | 110,135 | 140,001 | 29,867 | 3 | 1.00 | ALDNJC_08809, 08787, 08811 |
| Locus_16 | 6A_MBL_1 | DNA Cleavage (Metallo-nuclease) | contig_2 | 114,319 | 118,160 | 3,842 | 2 | 1.00 | ALDNJC_08792–ALDNJC_08793 |
| Locus_17 | Gabija (Island 2) | DNA Cleavage (GajAB) | contig_2 | 191,011 | 194,663 | 3,653 | 2 | 1.00 | ALDNJC_08854–ALDNJC_08855 |
| Locus_18 | 6A_MBL_2 (Island 2) | DNA Cleavage (Metallo-nuclease) | contig_2 | 204,044 | 207,906 | 3,863 | 2 | 1.00 | ALDNJC_08863–ALDNJC_08864 |
| Locus_19 | Avs19 (Island 2) | Abortive Infection (Executioner) | contig_2 | 208,544 | 211,291 | 2,748 | 1 | 1.00 | ALDNJC_08865 |

**Table S9: Summary of insertion sequence (IS) families and genomic abundance in *Streptomyces deccanensis* AA431**

| **Sequence ID** | **Family** | **Copy Number** | **Genome Percentage (%)** | **Total Base Pairs (bp)** |
| --- | --- | --- | --- | --- |
| contig_1 | IS1380 | 5 | 0.08% | 8,324 bp |
| contig_1 | IS200/IS605 | 5 | 0.05% | 4,681 bp |
| contig_1 | IS21 | 2 | 0.04% | 4,262 bp |
| contig_1 | IS5 | 9 | 0.11% | 10,954 bp |
| contig_1 | ISL3 | 1 | 0.02% | 1,703 bp |
| contig_2 | IS110 | 1 | 0.52% | 1,683 bp |
| **Total** | **—** | **23** | **0.31%** | **31,607 bp** |

**Table S10: Genomic coordinates and classification of prophage regions predicted on contig 1 of *Streptomyces deccanensis* AA431 by VirSorter2 and VIBRANT**

| **Prophage Region** | **Vir**  **Sorter2 Coordinates (bp)** | **Vir**  **Sorter2 Length**  **(kb)** | **Vir**  **Sorter2**  **Score** | **Viral Hallmark Genes** | **VIBRANT Length (kb)** | **VIBRANT Quality / Lifestyle** | **Adjacent Genomic Context** |
| --- | --- | --- | --- | --- | --- | --- | --- |
| Prophage 1 | 2,518,319–2,572,678 | 54.36 | 0.907 | 7 | 48.31 | Medium quality / Lysogenic | Encompasses BGC Region 1.15 |
| Prophage 2 | 5,463,110–5,514,245 | 51.14 | 0.9 | 7 | — | — | Overlaps BGC Region 1.21 |
| Prophage 3 | 6,687,425–6,779,654 | 92.23 | 0.893 | 8 | 55.60 | Low quality / Lysogenic | — |
| Prophage 4 | 7,516,383–7,532,427 | 16.05 | 0.853 | 2 | 16.68 | Low quality / Lysogenic | Core proviral region |

**Table S11: Genomic coordinates and catalytic features of IS200/IS605-family *tnpB* loci in *Streptomyces deccanensis* AA431**

| **Locus Tag** | **Coordinates (bp)** | **Strand** | **Protein Length (aa)** | **RuvC Catalytic Triad** | **Structural Status** |
| --- | --- | --- | --- | --- | --- |
| ALDNJC_05024 | 5,686,023–5,687,222 | − | 399 | D–E–D | Full-length |
| ALDNJC_05102 | 5,761,656–5,762,828 | + | 390 | D–E–D | Full-length |
| ALDNJC_05240 | 5,917,052–5,917,840 | + | 262 | D–E–G | C-terminal truncation; D→G substitution in RuvC-III |
| ALDNJC_06444 | 7,275,314–7,276,519 | + | 401 | D–E–D | Full-length |
| ALDNJC_07845 | 8,856,011–8,857,216 | − | 401 | D–E–D | Full-length |
